# An orphan receptor reshapes opioid signaling and controls opioid intake

**DOI:** 10.64898/2026.12.02.770591

**Authors:** Clementine Fillinger, Léa Tochon, Lauren Wills, Kwanghoon Park, Junshi Wang, Estefanía Moreno, Marion Sourty, Florence Allain, Beatriz Antolin-Fontes, Kwong Tai Cheng, Doug Barrows, Carol A. Paronis, Dana Lengel, Alex Smith, Adam Catto, Sylvia M. Lipford, Cuidong Wang, Ning Sheng Cai, Dhara Liyanage, Celine Chien, Thomas Carroll, Marc Ciruela-Jardí, Berta Carrasco-Martinez, Yuanjun He, Md Taufiq Nasseef, Stephanie Ford-Scheimer, Xin Hu, Hu Zhu, Samarjit Patnaik, Tae Gyun Yang, Lin Ye, Julien Catanese, Jack Bergman, Brigitte L. Kieffer, Emmanuel Darcq, Leonardo Pardo, Sergi Ferré, Purva Bali, Theodore M Kamenecka, Paul J. Kenny, Inés Ibañez-Tallon

**Author notes:** Institut des Neurosciences Cellulaires et Intégratives, CNRS UPR3212, Université de Strasbourg, 8 allée du Général Rouvillois, 67084 Strasbourg Cedex, France. Department of Neuroscience, College of Medicine, Medical University of South Carolina, Charleston, SC 29425, USA. Department of Mathematics, College of Science and Humanities, Prince Sattam Bin Abdulaziz University, Al-Kharj, Saudi Arabia (Md Taufiq Nasseef). These authors contributed equally: Clementine Fillinger, Léa Tochon, Lauren Wills, and Kwanghoon Park. These authors jointly supervised this work: Paul J. Kenny and Inés Ibañez-Tallon.

## Abstract

Opioids are powerful analgesics, but dependence and fatal overdose motivate the search for molecular targets that regulate drug intake. They act through the µ-opioid receptor (MOR), which suppresses neuronal activity and transmitter release throughout the brain, except in a midbrain circuit implicated in drug abuse, where receptor activation is excitatory. Combining brain-wide mapping, circuit manipulations, and molecular and pharmacological assays, we identify the orphan receptor GPR151 as a determinant of this excitatory response through heteromer formation with MOR. Peptides that disrupt this heteromer, small-molecule GPR151 inverse agonists, and *Gpr151* deletion all abolish the excitatory response. Genetic deletion of *Gpr151* in mice or pharmacological inhibition of GPR151 in mice and rhesus monkeys also increases opioid self-administration. Together, these findings establish that GPR151–MOR heteromer formation switches opioid signaling from inhibition to excitation and identify GPR151 as a druggable target for regulating opioid intake.

## INTRODUCTION

Separating the analgesia produced by opioids from their addiction and overdose liability remains a central challenge^1,2^. Of the three classical opioid receptors, µ-, δ- and κ-, all G protein-coupled receptors (GPCRs)^3–5^, the µ-opioid receptor (MOR), encoded by *OPRM1*, is the principal mediator of analgesia, reinforcement and respiratory depression^6,7^. Opioid use is reinforced both by the reward and by relief from withdrawal-associated aversion^8^, and MOR acts across pain, rewards and affective circuits, with effects that depend on the cells and synapses in which the receptor is expressed ^9,10^. Understanding opioid responses therefore requires identifying MOR-expressing populations and determining how their local molecular environment shapes receptor function.

MOR is classically inhibitory, suppressing neuronal activity and transmitter release^11^, yet it can raise circuit activity indirectly by suppressing inhibitory inputs as in the VTA and hippocampus^12–14^. The habenula reveals a different form of facilitation: MOR activation inhibits habenular neurons yet potentiates evoked excitatory transmission from some of their terminals^15,16^. Receptor expression alone therefore does not predict the consequences of opioid exposure, and what sets the direction of opioid modulation remains unresolved.

The question matters for addiction because the habenula translates rewarding and aversive experience into motivated behavior, linking forebrain inputs to the midbrain and brainstem systems that regulate dopamine and serotonin signaling^17,18^. In the lateral habenula, projection-specific synaptic adaptations follow drug exposure^19,20^, and MOR suppresses both glutamatergic and GABAergic inputs^21^. The medial habenula-interpeduncular nucleus (MHb-IPN) pathway has an unusual presynaptic organization, with cholinergic/glutamatergic ventral and glutamatergic/peptidergic dorsal inputs^22,23^, and a precedent for facilitatory GPCR signaling: GABAB receptor activation potentiates transmission at ventral terminals^24,25^.

Within this pathway, the orphan GPCR GPR151 is well placed to shape the presynaptic context of MOR signaling. It is highly enriched in habenular neurons in rodents and humans and is distributed along both medial and lateral pathways^26,27^; it localizes to axonal and presynaptic membranes and to synaptic vesicles, and it couples to Gα_o1_^27^. Deleting *Gpr151* disrupts evoked neurotransmission and nicotine-induced short-term plasticity, reduces behavioral sensitivity to nicotine and increases nicotine self-administration at high doses^27^, connecting the receptor to synaptic function and to the regulation of drug intake.

Here we asked whether GPR151 sets the direction of MOR-mediated synaptic modulation and links it to opioid intake. We characterized habenular circuit responses to oxycodone exposure, withdrawal and chemogenetic activation, and built a multimodal molecular atlas of opioid-responsive habenular populations. We show that the GPR151-MOR association is required for opioid-induced potentiation of excitatory transmission at cholinergic MHb-IPN synapses, and that genetic or pharmacological disruption of GPR151 increases opioid self-administration. GPR151 thus emerges as a molecular determinant of context-dependent opioid signaling and a pharmacologically accessible regulator of opioid consumption.

## RESULTS

### Multimodal characterization reveals oxycodone- and withdrawal-driven changes across the MHb–IPN circuit

Opioid use disorder involves progressive neural adaptations across drug exposure and withdrawal, but the underlying circuit dynamics remain unclear. An unbiased whole-brain iDISCO+ screen of cFos expression after acute oxycodone identified 28 responsive regions among 278 surveyed, including the medial habenula (MHb) (Figure 1A-C^28^). The MHb and its target, the interpeduncular nucleus (IPN), are among the most µ-opioid-receptor (MOR)-dense structures in the brain, so we followed this circuit across acute, chronic and withdrawal states.

**Figure 1.**
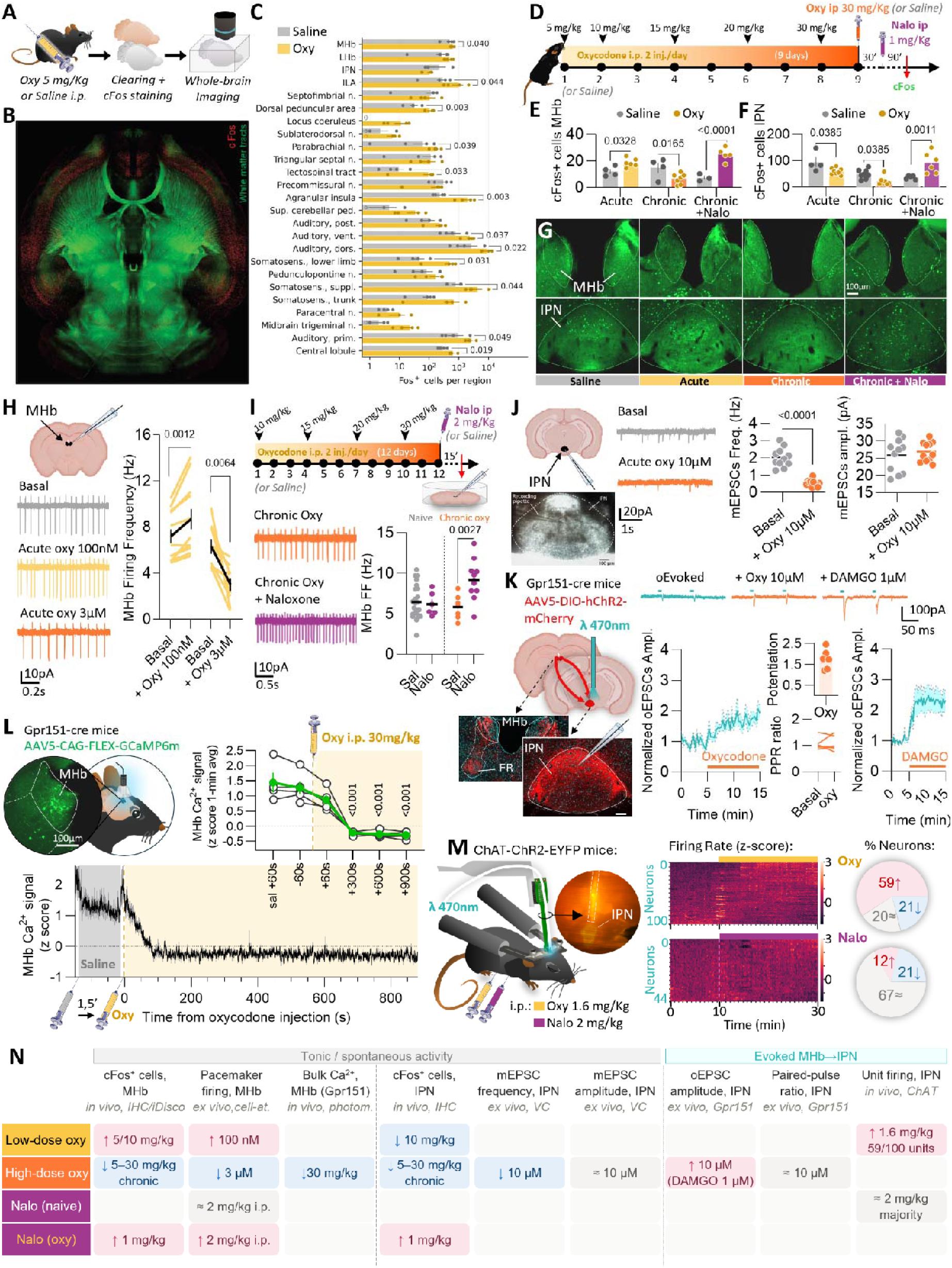
Multimodal characterization reveals oxycodone- and withdrawal-driven changes across the MHb–IPN circuit. (A-C) Whole-brain iDISCO+ c-Fos mapping 120 min after saline or oxycodone (5 mg/kg, i.p.). (A) Workflow. (B) Light-sheet image: c-Fos+ cells, red; white-matter tracts, green. (C) c-Fos+ counts in 25 regions^28^. (D-G) c-Fos after acute or chronic oxycodone and withdrawal. (D) Protocol: oxycodone (5–30 mg/kg, escalating) or saline i.p. twice daily for 9 days; naloxone (1 mg/kg) 30 min after the last injection. (E, F) c-Fos+ cells/section in MHb (E) and IPN (F); points, mice. (G) Representative MHb (top) and IPN (bottom) immunofluorescence. (H) Cell-attached MHb firing before and during oxycodone (100 nM or 3 μM; separate cells). Lines, neurons; black, mean. n=12/9 cells from 7/5 mice. (I) MHb firing in naive and oxycodone-dependent mice given saline or naloxone (2 mg/kg, i.p.) before slice preparation. n=23/6/7/11 neurons from 11/4/4/6 mice. (J) IPN mEPSCs without or with oxycodone (10 μM), in TTX and picrotoxin. n=11 cells/condition from 3/2 mice. (K) IPN oEPSCs evoked by 470-nm stimulation of ChR2-expressing habenular terminals in *Gpr151-Cre* mice: normalized amplitude during oxycodone (10 μM) or DAMGO (1 μM), with summary of potentiation and paired-pulse ratio (S2/S1); n=6/11 cells from 2/5 mice. FR, fasciculus retroflexus; scale bar, 100 μm. (L) Fiber photometry of GCaMP6m in Gpr151⁺ habenular neurons after oxycodone (30 mg/kg, i.p.; n=5 mice). Top right, mean z score over 1-min windows ending at the indicated time after injection and over the preceding minute (−60 s); grey, individual mice; green, mean±SEM. Bottom, z score aligned to injection. (M) IPN silicon-probe recordings during photostimulation of cholinergic MHb terminals in anesthetized ChAT-ChR2-EYFP mice. Heatmaps, z-scored firing of light-responsive units before and after oxycodone (1.6 mg/kg; 100 units, 5 mice) or naloxone (2 mg/kg; 44 units, 3 mice). Pie charts, proportions increased, decreased or unchanged. (N) Summary of (A–M): spontaneous activity (left) and evoked MHb–IPN transmission (right); ↑ increase, ↓ decrease, ≈ no significant change versus controls. Statistical tests, test statistics and p values for all panels are given in Table S1.

Acute oxycodone (10 mg/kg, i.p.) increased cFos+ cell density in the MHb and decreased it in the IPN (Figures 1D-G). After a chronic escalating regimen (5–30 mg/kg, twice daily, days 1–9), MHb cFos fell below saline levels while IPN suppression persisted, and naloxone-precipitated withdrawal (1 mg/kg, i.p.) reversed both, increasing cFos in the MHb and the IPN relative to mice given naloxone after chronic saline (Figures 1E and 1F).

Cell-attached recordings in acute slices revealed concentration-dependent effects of oxycodone on spontaneous MHb firing: 100 nM increased pacemaker frequency, whereas 3 µM reduced it (Figure 1H). In slices from non-dependent and oxycodone-dependent mice given saline or naloxone (2 mg/kg, i.p.), naloxone did not alter MHb firing in non-dependent controls but increased it in dependent mice (Figure 1I), consistent with the increased MHb cFos during withdrawal (Figure 1E).

Oxycodone affected spontaneous and evoked transmission in the IPN in opposite directions. In IPN whole-cell recordings, oxycodone (10 µM) reduced mEPSC frequency without changing amplitude (Figure 1J), consistent with reduced action-potential-independent glutamate release. For evoked transmission, we recorded optically evoked EPSCs (oEPSCs) in IPN neurons of Gpr151-Cre mice expressing ChR2 in the habenula, giving genetic access to the habenular population projecting to the IPN (Figure 1K): oxycodone (10 µM) increased oEPSC amplitude with no change in the paired-pulse ratio (PPR), as did DAMGO (1 µM). In vivo, fiber photometry of GCaMP6m in Gpr151 MHb neurons showed that acute oxycodone (30 mg/kg, i.p.) suppressed the signal from 5 min post injection to the end of the session (Figure 1L), whereas silicon-probe recordings in the IPN of anesthetized ChAT-ChR2 mice, during stimulation of cholinergic MHb terminals, showed that oxycodone (1.6 mg/kg, i.p.) increased firing in most units (59% increased, 21% decreased, 20% unchanged; Figure 1M); naloxone left most units unchanged in non-dependent mice (67%).

Three patterns emerge (Figure 1N): spontaneous MHb activity responds bidirectionally, low doses raising and high doses lowering firing, calcium and cFos; spontaneous IPN transmission is suppressed throughout; and naloxone, inert in non-dependent mice, reverses both patterns in dependent mice. Evoked MHb→IPN transmission is the exception, being potentiated by oxycodone and DAMGO without a change in PPR. The same agonist therefore suppresses spontaneous activity yet potentiates evoked transmission, a paradox we return to below.

### Chemogenetic activation of Gpr151+ MHb→IPN neurons increases anxiety-like behavior and reshapes habenular functional connectivity

To drive this projection selectively, Gpr151-Cre mice received a retrograde Cre-dependent AAV in the IPN expressing hM3Dq or mCherry in MHb→IPN projection neurons (Figure 2A). CNO increased MHb c-Fos+ cells in hM3Dq mice, confirming engagement of the targeted population, and reduced open-arm time in the elevated plus maze (n=24 per group; Figure 2A), consistent with the implication of this circuit in anxiety- and withdrawal-related states29,30.

**Figure 2.**
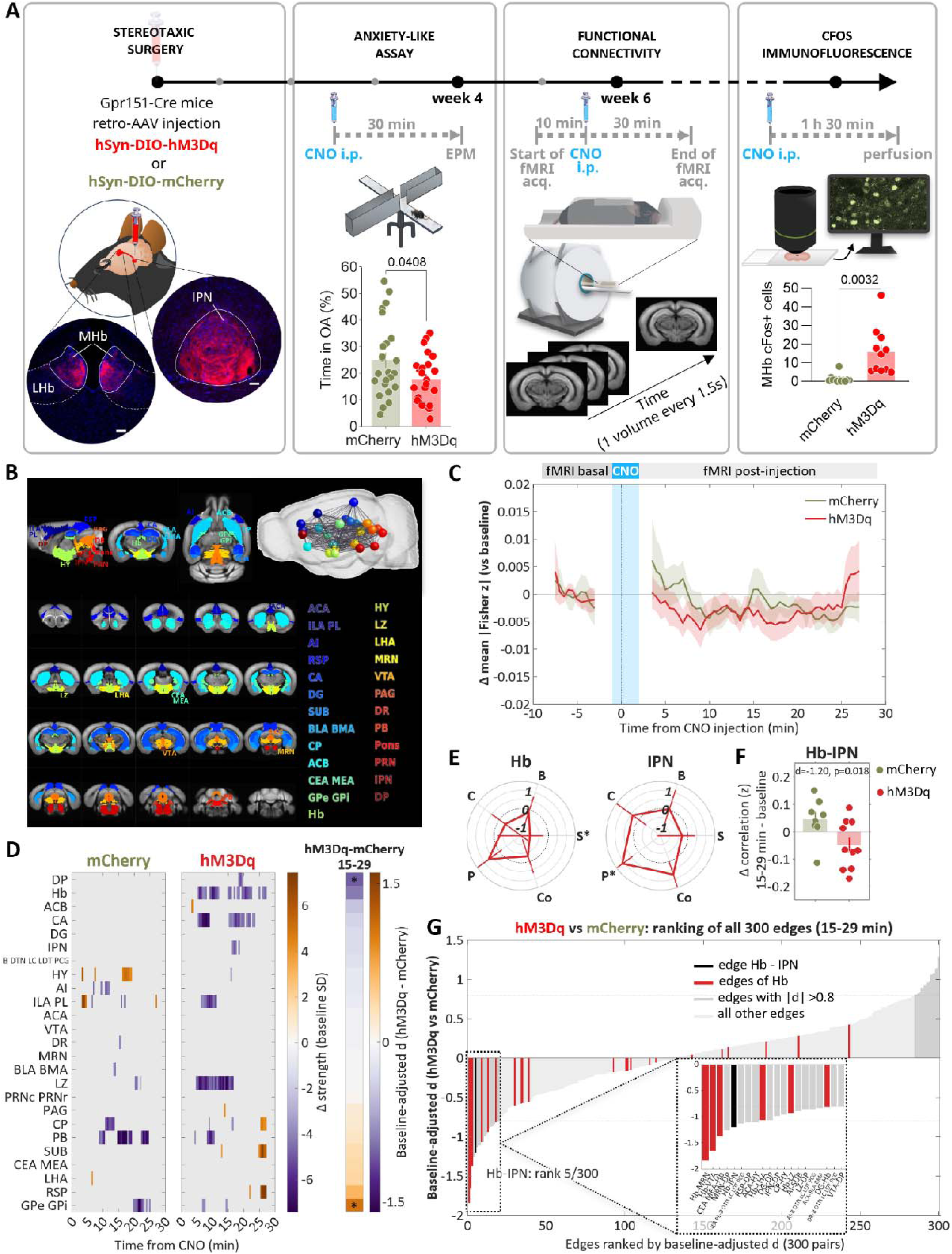
Chemogenetic activation of Gpr151+ MHb→IPN neurons increases anxiety-like behavior and reshapes habenular functional connectivity. (A) Design and readouts. *Gpr151-Cre* mice received IPN injections of AAVrg-hSyn-DIO-hM3D(Gq)-mCherry or AAVrg-hSyn-DIO-mCherry; insets, mCherry in habenula and IPN (scale bars, 80 µm). Week 4, elevated plus maze 30 min after CNO (3 mg/kg, i.p.); week 6, 40-min fMRI under dexmedetomidine–isoflurane (10-min baseline, then CNO), analyzed in (B)–(G). Graphs, open-arm time (n=24 per group) and MHb c-Fos+ cells (n=12 and 11); points, mice. (B–G) Resting-state fMRI after chemogenetic activation. (B) The 25 ROIs (Table S2) and, upper right, a 3D rendering of the 300 connections. (C) Change in mean |Fisher z| across the 300 pairs relative to baseline, in 3-min sliding windows; mCherry (olive), hM3Dq (red). Blue band, volumes excluded for injection-related motion; no group comparison was performed on this whole-network measure. (D) Mean signed strength per ROI over time, as change from baseline in baseline SD; changes below 3.7 SD (mCherry 95th percentile) masked; ROIs ordered by the hM3Dq − mCherry effect. Right, baseline-adjusted Hedges’ d over 15–29 min (violet, lower in hM3Dq; orange, higher); *p<0.05 (DP, GPe_GPi). (E) Graph metrics of Hb and IPN over 15–29 min: baseline-adjusted Hedges’ d for signed strength (S), betweenness (B), clustering (C), participation (P) and core/periphery (Co). Whiskers, 95% bootstrap CI; dashed circle, d=0. (F) Hb–IPN connectivity (Fisher z, 15–29 min minus baseline); points, mice. (G) All 300 ROI pairs ranked by baseline-adjusted Hedges’ d (15–29 min). Red, the 24 Hb edges; black, Hb–IPN (d=−1.20, rank 5); dashed lines, d=±0.8. Inset, the 20 edges with d<−0.8, the largest Hb–MRN (−1.84) and Hb–VTA (−1.65); full ranking in Table S3. Statistical tests, test statistics and p values for all panels are given in Table S1.

Resting-state fMRI was acquired before and after CNO under low-dose anesthesia (mCherry, n=8; hM3Dq, n=10; Figure 2A), and functional connectivity assessed across a 25-region, 300-edge network (Figure 2B). Over the window of maximum CNO effect (15–29 min), global connectivity was unchanged (Figure 2C), indicating a regional rather than brain-wide effect. Signed node strength decreased most in the habenula (Hb), IPN and dorsal peduncular area, whereas the globus pallidus changed in the opposite direction (Figure 2D), and graph metrics confirmed reduced signed strength in the Hb and an increased participation coefficient in the IPN (Figure 2E). Hb–IPN and Hb–VTA connectivity were reduced in hM3Dq mice (Figure 2F); Hb–IPN ranked fifth among the 300 edges, and five of the ten largest decreases involved the Hb (Figure 2G).

Activating the Gpr151+ MHb→IPN projection therefore leaves whole-brain connectivity intact but selectively decouples the habenula from the IPN and the VTA, and promotes anxiety-like avoidance.

### Gpr151 manipulation modulates selective oxycodone-related behaviors

We next asked whether activating the same population at the somatic level alters behavior across oxycodone exposure and withdrawal. Gpr151-Cre mice received bilateral intra-MHb Cre-dependent hM3Dq-mCherry or mCherry, then an escalating oxycodone regimen (5–30 mg/kg, twice daily for 11 days) followed by deprivation, with CNO before each test (Figure 3A). During exposure, hM3Dq activation increased time in the center of the open field and reduced thigmotaxis without changing distance traveled (Figure 3B), the opposite direction to the open-arm avoidance produced by the same manipulation in drug-naive mice (Figure 2A); hot-plate latency and social interaction were unchanged, as was every measure during early withdrawal. In a separate cohort tested for oxycodone self-administration (0.1–0.6 mg/kg/infusion; Figure 3C), hM3Dq activation reduced intake at 0.1 mg/kg/infusion but not at higher unit doses, and altered neither drug-free seeking (Figure 3D) nor food-maintained responding (Figure 3E).

**Figure 3.**
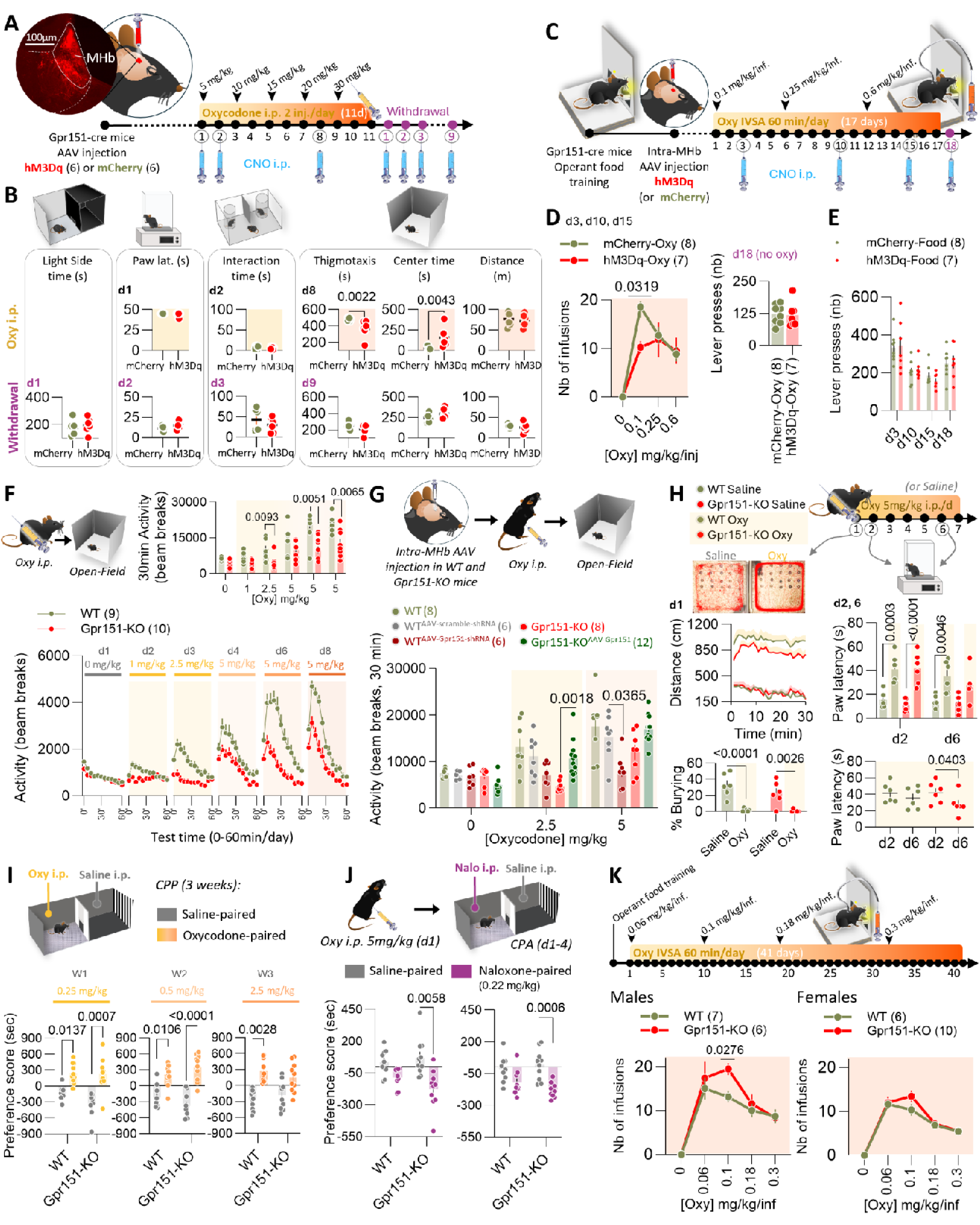
Gpr151 manipulation modulates selective oxycodone-related behaviors. (A-B) Chemogenetic activation of Gpr151+ MHb neurons during oxycodone exposure and withdrawal. (A) Bilateral intra-MHb AAV8-DIO-hM3Dq-mCherry or AAV8-DIO-mCherry in *Gpr151-Cre* mice (n=6 per group); inset, MHb mCherry. Oxycodone i.p. twice daily for 11 days (5–30 mg/kg), then deprivation; CNO before each test. (B) Behavioral battery during exposure (top) and withdrawal (bottom); olive, mCherry; red, hM3Dq. Day-1 paw withdrawal latency was not analyzed (11 of 12 mice reached the 45-s cutoff). (C–E) Oxycodone self-administration under chemogenetic activation. (C) Protocol: food training, intra-MHb AAV, then 17 days of self-administration at ascending unit doses (0.1, 0.25, 0.6 mg/kg/infusion); CNO on days 3, 10 and 15 and a drug-free session on day 18. (D) Infusions earned on days 3, 10 and 15 (n=8 and 7), groups differing at 0.1 mg/kg/infusion only, and active lever presses on day 18. (E) Active lever presses in food-trained mice on the same CNO schedule (n=8 and 7). (F–H) Oxycodone responses after Gpr151 manipulation. (F) Locomotor response to repeated oxycodone in WT (n=9) and *Gpr151*-KO (n=10) mice: top, first 30 min of each session (0, 1, 2.5, 5, 5 and 5 mg/kg i.p. on days 1, 2, 3, 4, 6 and 8); bottom, 5-min bins over 60 min. (G) 30-min locomotor response to saline and oxycodone (2.5 and 5 mg/kg) after regional Gpr151 manipulation: WT (n=8), WT scramble-shRNA (n=6), WT *Gpr151*-shRNA (n=6), *Gpr151*-KO (n=8), Gpr151-KO AAV-*Gpr151* (n=12). (H) Oxycodone (5 mg/kg daily, 7 days) or saline in WT and *Gpr151*-KO mice (n=6 per group): locomotor tracks, distance and marbles buried on day 1, and hot-plate latency on days 2 and 6. (I–K) Place conditioning and self-administration in *Gpr151*-KO mice. (I) Oxycodone conditioned place preference over three weeks at ascending doses (0.25, 0.5, 2.5 mg/kg i.p.). Preference score, post-test minus pre-test time in the same compartment; gray, saline-paired; yellow and orange, oxycodone-paired. W1, WT n=10, KO n=9; W2 and W3, n=10 per genotype. (J) Naloxone-precipitated place aversion after a single oxycodone exposure (5 mg/kg; naloxone 0.22 mg/kg); purple, naloxone-paired; two cohorts, each WT n=9, KO n=10. (K) Oxycodone self-administration at 0.06–0.3 mg/kg/infusion in male and female WT and *Gpr151*-KO mice (males, n=7 and 6; females, n=6 and 10); genotypes differ at 0.1 mg/kg/infusion in males only. Statistical tests, test statistics and p values for all panels are given in Table S1.

Chemogenetic activation of Gpr151+ MHb neurons thus selectively altered anxiety-related behavior during oxycodone exposure and reduced intake at a low unit dose. We therefore asked whether GPR151 itself contributes to opioid responses, starting with oxycodone-induced locomotor activation^31^. Gpr151-KO mice showed blunted acute hyperlocomotion and reduced locomotor sensitization to repeated oxycodone (Figure 3F); AAV-shRNA knockdown of *Gpr151* in the MHb–IPN pathway reproduced this phenotype and AAV-mediated re-expression in Gpr151-KO mice restored near wild-type responses (Figure 3G), localizing the behavioral requirement to this projection. Under a seven-day regimen (5 mg/kg daily; Figure 3H), oxycodone suppressed marble burying in both genotypes, and oxycodone-induced antinociception was initially preserved but declined by day 6 in Gpr151-KO mice, suggesting faster tolerance.

We next asked whether these blunted responses extend to the rewarding and reinforcing effects of oxycodone. Over three weeks of conditioning at ascending doses (0.25, 0.5 and 2.5 mg/kg, i.p.), both genotypes preferred the oxycodone-paired compartment at 0.25 and 0.5 mg/kg, whereas at 2.5 mg/kg the preference was significant in wild-type but no longer detectable in Gpr151-KO mice (Figure 3I); acute rewarding efficacy is therefore preserved at the doses supporting preference in wild-type mice, and the attenuation at 2.5 mg/kg parallels the loss of antinociception by day 6 (Figure 3H). By contrast, a single oxycodone priming injection (5 mg/kg, i.p.) was sufficient for Gpr151-KO, but not wild-type, mice to develop conditioned place aversion to naloxone (0.22 mg/kg, i.p.), a dissociation replicated in an independent cohort (Figure 3J). Finally, in self-administration across 0.06–0.3 mg/kg/infusion, male Gpr151-KO mice earned more infusions than wild-type mice at 0.1 mg/kg/infusion, females differing in the same direction without reaching significance (Figure 3K); infusions peaked at the lowest unit doses in both genotypes, so the phenotype is increased oxycodone taking along the descending limb of the dose-response function, the opposite of the reduced intake produced by chemogenetic activation at the same unit dose (Figure 3D).

GPR151 loss therefore blunts locomotor sensitization and the persistence of antinociception, permits naloxone-conditioned aversion after a single exposure, and increases oxycodone intake, so this pathway regulates consumption bidirectionally.

### GPR151 and MOR occupy shared compartments in the MHb and converge at MHb-IPN terminals

We therefore asked whether GPR151 and MOR share habenular compartments, neurons and MHb–IPN terminals. Habenular tissue was profiled by snRNA-seq from mice after two weeks of oxycodone self-administration and from food-trained controls, resolving 16 populations (Figures 4A–C), including five clusters with non-habenular or incoherent profiles that reflect a dissection variability intrinsic to the epithalamus and that also limits human habenular snRNA-seq^32^. Re-clustering the MHb nuclei resolved six transcriptionally distinct subpopulations named by anatomical position: ventro-medial (MHbVm), ventro-lateral (MHbVl), dorsal (MHbD), superior (MHbS), the border population HbX, and MHb/LHb-other (Figures 4D and 4E). *Oprm1* and *Gpr151* occupied overlapping but distinct territories converging at MHbVl, HbX and MHb/LHb-other (Figure 4F). Aligning these populations onto Visium HD maps with cell2location confirmed that the compartments correspond to spatially discrete territories (Figures 4G and 4H); *Gpr151* signal concentrated in the ventral MHb and HbX, *Oprm1* along the lateral border, the two domains converging at MHbVl and HbX (Figures 4H and 4I).

**Figure 4.**
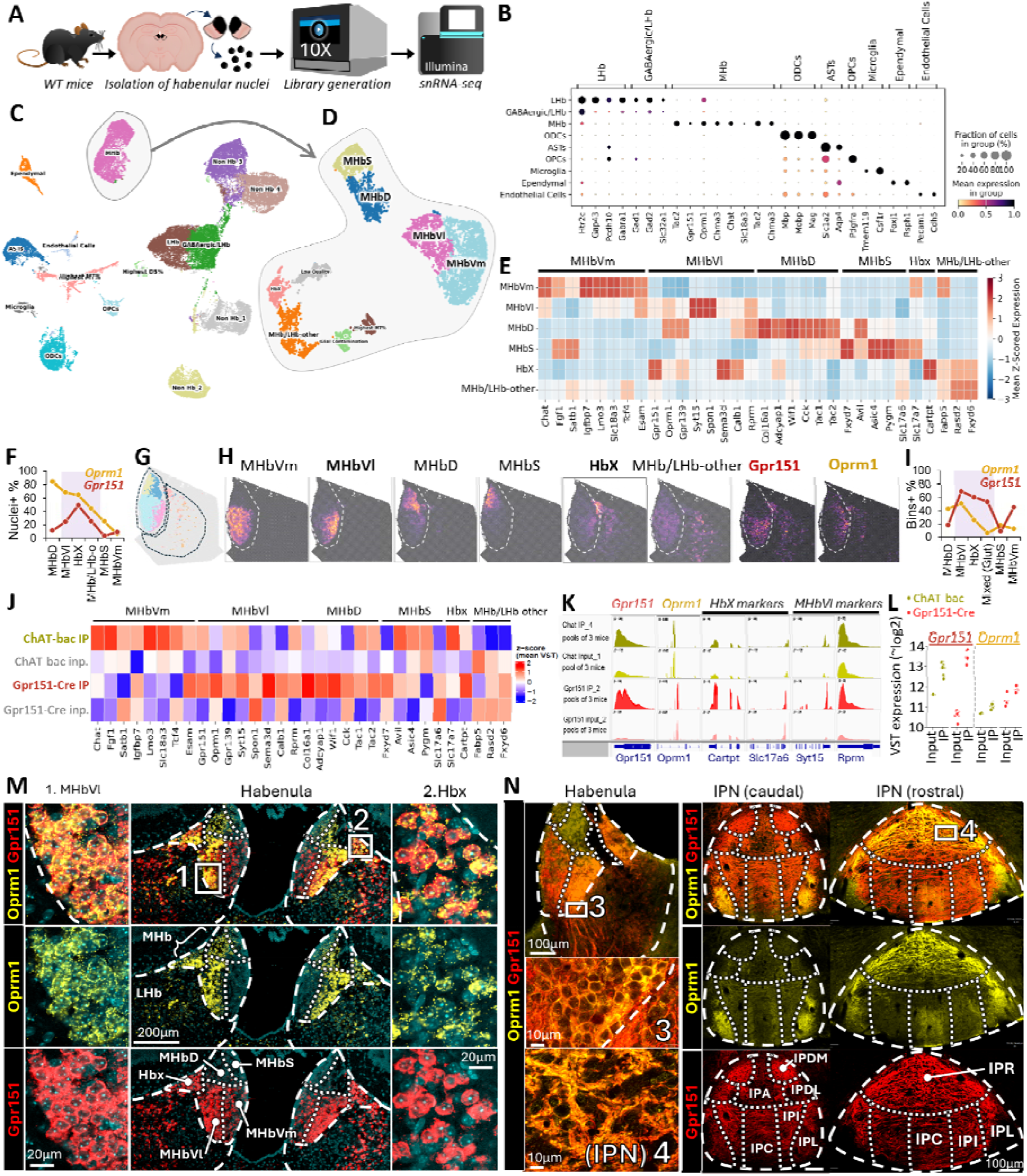
GPR151 and MOR occupy shared compartments in the MHb and converge at MHb–IPN terminals. (A) Habenular nuclei from WT mice profiled by single-nucleus RNA sequencing; five samples from 20 mice, 54,062 nuclei. (B) Dot plot of canonical markers across annotated habenular and non-neuronal populations: LHb, GABAergic/LHb, MHb, oligodendrocytes (ODCs), astrocytes (ASTs), OPCs, microglia, ependymal and endothelial cells. Dot size, percentage of nuclei expressing the gene; color, mean expression. (C) UMAP of all habenular nuclei, colored by annotated cell type, including non-habenular populations (Non Hb_1-4) and the quality-control groups Highest MT% and Highest DS%. (D) UMAP of reclustered MHb nuclei, colored by subpopulation: MHbVm, MHbVl, MHbD, MHbS, the border population HbX, and MHb/LHb-other. (E) Mean z-scored expression of compartment marker genes across the six MHb compartments. (F) Percentage of nuclei expressing *Oprm1* and *Gpr151* in each MHb compartment (snRNA-seq). (G and H) Visium HD maps of the habenula (3 mice) deconvolved with cell2location against the snRNA-seq reference. (G) Whole habenula, colored by compartment. (H) Per-compartment abundance maps and bin-level maps of *Gpr151* and *Oprm1*. (I) Percentage of Visium HD bins expressing *Oprm1* and *Gpr151* in each compartment. (J–L) TRAP from ChAT-bac;TRAP and Gpr151-Cre;TRAP mice, anti-GFP immunoprecipitation (IP) against the corresponding input; three mice pooled per sample. (J) Z-scored mean VST expression for the four sample types across the compartment markers, ordered as in (E). (K) IGV tracks for *Gpr151*, *Oprm1, Cartpt, Slc17a6, Syt15 and Rprm*. (L) *Gpr151* and *Oprm1* expression (VST) in IP and input samples of both lines. (M) RNAscope for *Oprm1* and *Gpr151* in the habenula of one WT mouse: (1) MHbVl and (2) HbX, showing both transcripts in the same somata. (N) Immunofluorescence for MOR and GPR151 in the habenula and at MHb–IPN terminals (rostral and caudal IPN) of one WT mouse. All panels descriptive; no statistical tests applied.

Nuclear transcript detection leaves open whether Oprm1 mRNA is actively translated. We therefore used TRAP-seq to profile ribosome-associated mRNAs in ChAT-positive MHb neurons and in the broader Gpr151-Cre habenular population. Scoring the compartment markers of Figure 4E across IP and input fractions reproduced the snRNA-seq assignment (Figure 4J): the ChAT-bac;TRAP IP was enriched for the MHbVm block and depleted of MHb/LHb-other markers, as expected for a cholinergic driver, whereas the Gpr151-Cre IP was enriched for the MHbVl (*Gpr151, Oprm1, Syt15, Sema3d, Rprm*) and MHbD blocks and for the HbX marker Cartpt, and was the fraction in which Oprm1 was relatively highest. MHbVl and HbX, the compartments where the two receptors converge, are therefore both recovered in the Gpr151-Cre IP, placing these compartment identities, and Oprm1 itself, in the ribosome-associated pool rather than in nuclear transcripts alone. Read coverage at *Gpr151*, *Oprm1* and the HbX and MHbVl marker loci was higher in IP than in input for both drivers (Figure 4K), and both receptors were enriched in the IP relative to input in each line (Figure 4L).

Dual RNAscope for *Gpr151* and *Oprm1* in the wild-type habenula co-detected both transcripts within individual somata in MHbVl and HbX, at the interface between the Gpr151-high ventral domain and the Oprm1-high lateral border (Figure 4M). Because the synaptic effect described in Figure 1 occurs at MHb terminals rather than at somata, we examined MOR and GPR151 protein by immunofluorescence in both compartments (Figure 4N): the two proteins overlapped in HbX and MHbVl, and more strongly in Gpr151-positive axon terminals in the IPN than in habenular somata, placing MOR at the site of release of the Gpr151+ MHb output. MHbVl is a cholinergic population projecting to the rostral IPN and HbX a Cartpt+ border population projecting to the dorsolateral IPN^33^, both inside the projection characterized in Figures 1–3.

### Oxycodone exposure lowers Gpr151 but not MOR, and MOR expression survives Gpr151 deletion

GPR151 could support opioid responses either by maintaining MOR abundance or by modifying MOR function. Testing the first possibility, comparison of oxycodone self-administration with food controls identified MHb neurons as the habenular population with the most differentially expressed genes (Figures 5A and 5B). Despite these changes, the compartment-specific pattern of Oprm1 expression was broadly preserved (Figure 5C), whereas the percentage of Gpr151-positive nuclei fell after oxycodone in every compartment except MHb/LHb-other, with the largest decreases in HbX and MHbVl, the two compartments in which the receptors converge (Figure 5C).

**Figure 5.**
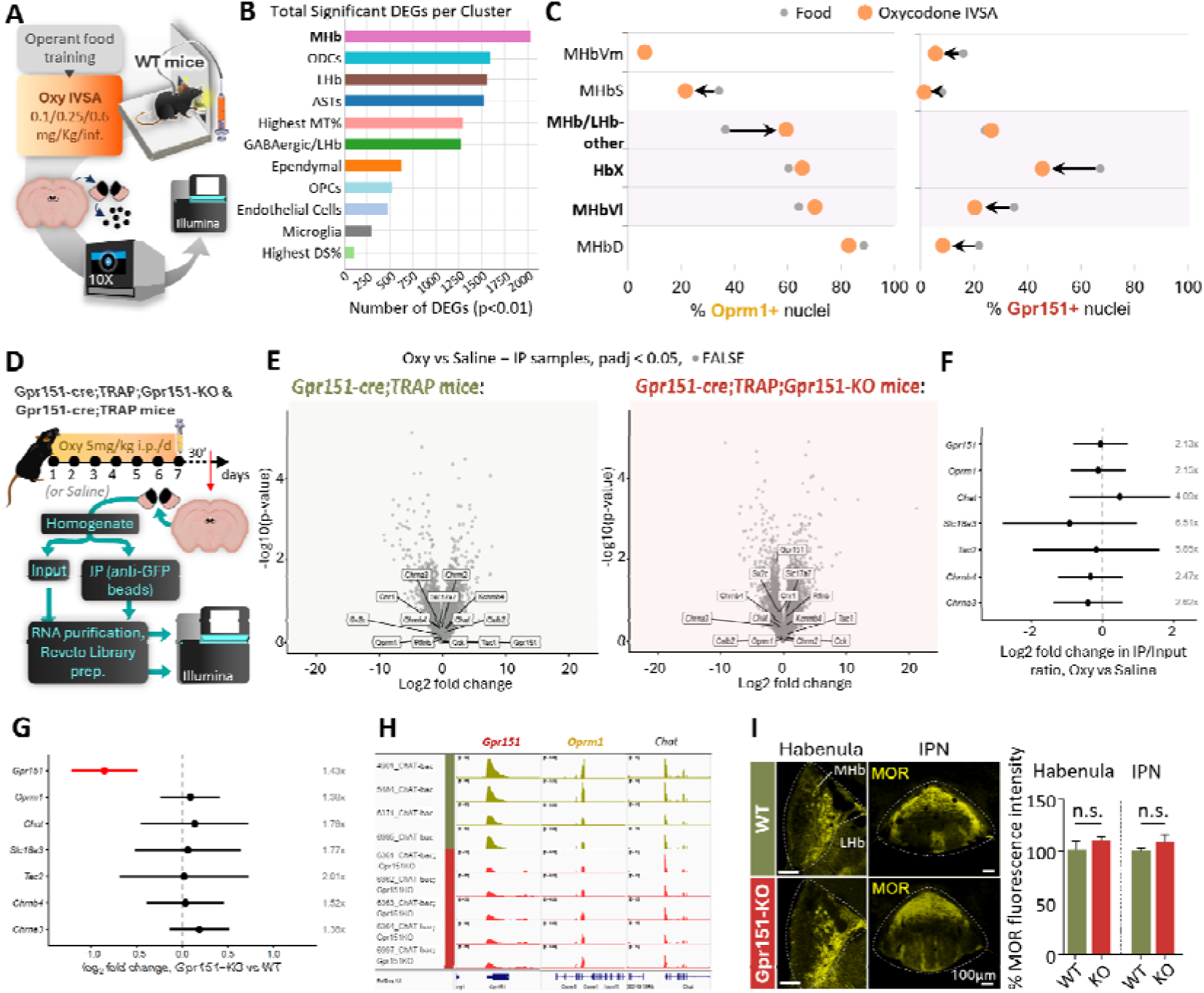
Oxycodone exposure lowers *Gpr151* but not MOR, and MOR expression survives *Gpr151* deletion. (A) WT mice trained on operant food responding then moved to intravenous oxycodone self-administration (0.1–0.6 mg/kg/infusion; n=8) or kept on food (n=12); habenular nuclei profiled by snRNA-seq after two weeks (two oxycodone and three food-control samples, four pooled mice each). (B) Differentially expressed genes per cluster, oxycodone versus food control (two versus three pooled samples); padj<0.01. (C) Percentage of Oprm1+ (left) and Gpr151+ (right) nuclei per MHb compartment, food control (grey) versus oxycodone (orange). Descriptive; no statistical test. (D) *Gpr151-Cre*;TRAP and *Gpr151-Cre*;TRAP;*Gpr151*-KO mice received oxycodone (5 mg/kg, i.p., days 1-7) or saline; habenula collected 30 min after the last injection and split into input and anti-GFP immunoprecipitate. Four groups, two samples each, three pooled mice per sample. (E) Volcano plots of oxycodone versus saline in IP samples from *Gpr151-Cre*;TRAP (left) and *Gpr151-Cre*;TRAP;*Gpr151*-KO (right) mice; 13,334 genes tested; labeled points, genes of interest. No gene reaches padj<0.05. (F) Log2 fold change of the IP/input ratio, oxycodone versus saline, with 95% CI, for *Gpr151, Oprm1, Chat, Slc18a3, Tac2, Chrnb4* and *Chrna3*. (G) Log2 fold change in immunoprecipitates, *Gpr151*-KO versus WT, with 95% CI, for the same genes (13,679 tested). Gpr151 (red) is reduced; the others are unchanged. (H) Read coverage at *Gpr151*, *Oprm1* and *Chat* in ChAT-TRAP IP samples from ChAT-bac;TRAP (n=4) and ChAT-bac;TRAP;*Gpr151*-KO (n=5) mice. (I) MOR immunofluorescence intensity in habenula and IPN of WT and *Gpr151*-KO mice (habenula, n=4 and 5; IPN, n=5 per genotype). Statistical tests, test statistics and p values for all panels are given in Table S1.

We next examined ribosome-associated transcripts after a shorter, non-contingent exposure (5 mg/kg, i.p., daily for seven days; Figure 5D). No gene reached an adjusted p value below 0.05 in either genotype (Figure 5E), and confidence intervals for oxycodone-associated changes in IP/input enrichment included zero for *Gpr151*, *Oprm1* and the MHb identity genes examined (Figure 5F). This regimen therefore produced no detectable change in the translatome, in contrast to the transcriptional differences after two weeks of self-administration, although two pools of three mice per condition cannot exclude smaller effects.

*Gpr151* deletion likewise produced no detectable reduction in MOR expression. TRAP-seq confirmed reduced *Gpr151* abundance in knockout IP samples, whereas Oprm1 and the cholinergic and MHb identity markers were unchanged (Figure 5G), and read coverage showed loss of the targeted Gpr151 region with preserved coverage at *Oprm1* and *Chat* (Figure 5H). MOR immunofluorescence did not differ between genotypes in MHb somata or IPN terminals (Figure 5I).

With MOR abundance intact in Gpr151-KO mice, GPR151 must act on MOR function rather than on its expression.

### GPR151 forms a functional heteromer with MOR and mediates paradoxical MOR-dependent potentiation at MHb–IPN synapses

We therefore returned to the potentiation described in Figure 1 and asked whether it requires GPR151. We injected AAV5-DIO-ChR2-mCherry into the habenula of Gpr151-Cre and Gpr151-Cre;Gpr151-KO mice and recorded oEPSCs from IPN neurons in acute slices (Figure 6A). Both oxycodone (10 µM) and DAMGO (1 µM) potentiated oEPSCs in control slices and neither did in Gpr151-KO slices (Figure 6B). The same dependence held in vivo: oxycodone enhanced responses to stimulation of cholinergic MHb terminals in ChAT-ChR2 but not in ChAT-ChR2;Gpr151-KO mice (Figure 6C).

**Figure 6:**
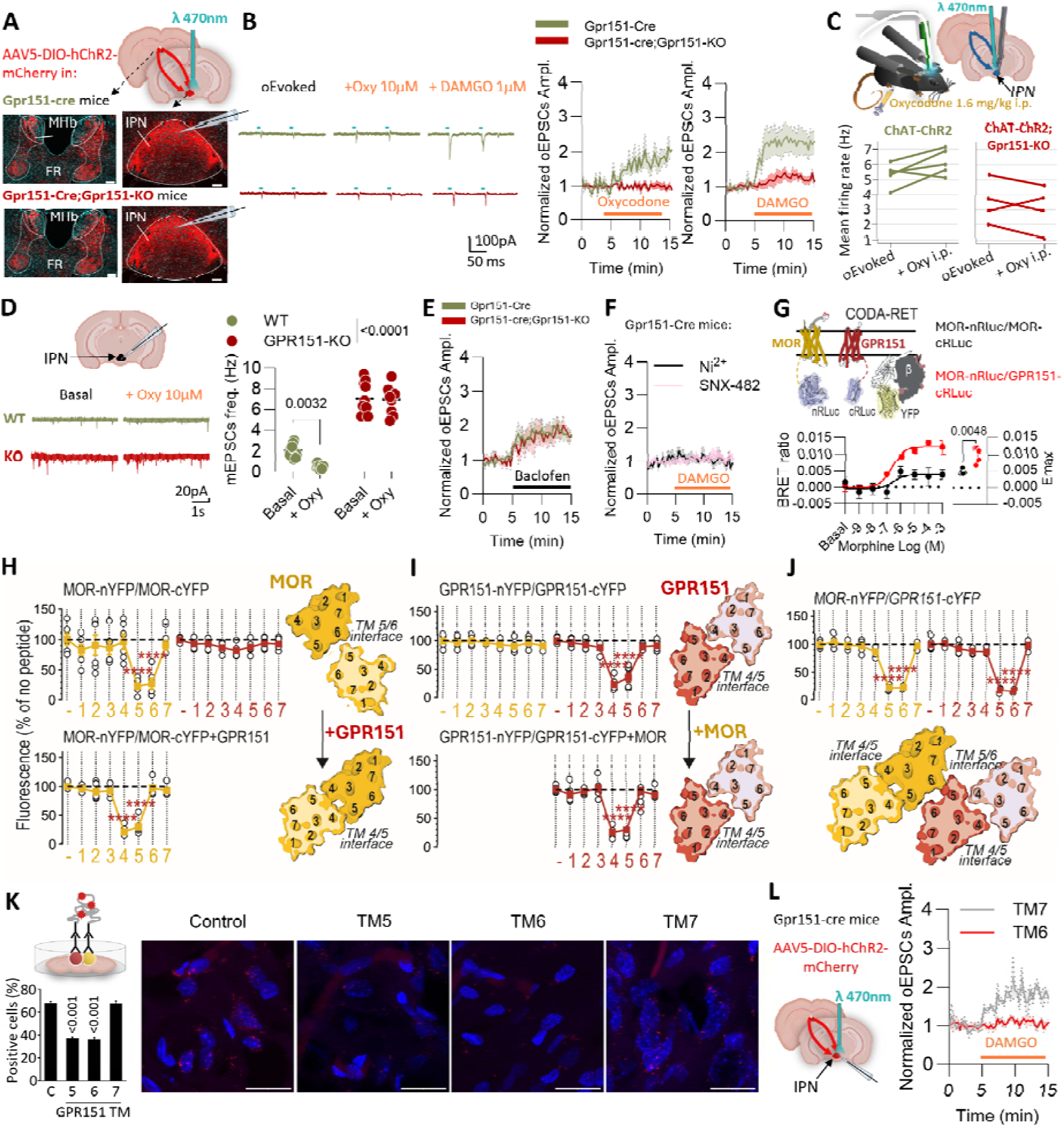
GPR151 forms a functional complex with MOR and mediates paradoxical MOR-dependent potentiation at MHb–IPN synapses. (A–C) GPR151 is required for opioid potentiation of MHb→IPN transmission. (A) AAV5-DIO-hChR2-mCherry in the MHb of Gpr151-Cre and Gpr151-Cre;Gpr151-KO mice; mCherry in MHb (left) and IPN terminals (right). FR, fasciculus retroflexus; scale bars, 100 µm. (B) Representative oEPSCs and normalized amplitude over time at baseline, during oxycodone (10 µM) and during DAMGO (1 µM): both agonists potentiated oEPSCs in Gpr151-Cre and neither in Gpr151-KO mice (oxycodone, n=6 cells from 2 mice per genotype; DAMGO, n=11 cells from 5 mice and n=9 from 4 mice). (C) Optotetrode recordings in the IPN before and after oxycodone (1.6 mg/kg, i.p.); each pair, one animal (ChAT-ChR2, n=5; ChAT-ChR2;Gpr151-KO, n=4). (D–F) Specificity of the GPR151 requirement. (D) Representative mEPSC traces before and during oxycodone (10 µM) and mEPSC frequency per cell (WT, n=11 cells from 3 mice; Gpr151-KO, n=10 cells from 2 mice); amplitude unchanged in both genotypes. (E) Normalized oEPSC amplitude during baclofen (1 µM): potentiation in both genotypes (n=6 and 5 cells from 2 mice each). Traces, Figure S1. (F) Normalized oEPSC amplitude during DAMGO (1 µM) in Gpr151-Cre slices treated with Ni²+ (50 µM; n=8 cells, 4 mice) or SNX-482 (100 nM; n=5 cells, 2 mice): no potentiation under either blocker. Traces, Figure S2. (G–K) MOR and GPR151 form a heteromer through defined transmembrane interfaces. (G) CODA-RET. Top, schematic. Bottom, morphine concentration–response curves of the BRET ratio for MOR-nRLuc/MOR-cRLuc (black) and MOR-nRLuc/GPR151-cRLuc (red), mean±SEM of triplicates, and Emax of five independent experiments. (H–J) Transmembrane peptide mapping by bimolecular fluorescence complementation. Yellow and red symbols, MOR- and GPR151-derived TM peptides; 1–7, TM helices; fluorescence as percentage of the no-peptide control (dashed line, 100%). Mean±SEM of triplicates from six independent experiments; ***p<0.001 versus control. Cartoons, proposed interfaces. (H) MOR-nYFP/MOR-cYFP without (top) or with (bottom) untagged GPR151. (I) GPR151-nYFP/GPR151-cYFP without (top) or with (bottom) untagged MOR. (J) MOR-nYFP/GPR151-cYFP with MOR-derived (top) or GPR151-derived (bottom) peptides. (K) Proximity ligation assay for endogenous MOR–GPR151 complexes in habenula sections treated with vehicle (C), the GPR151 TM5 or TM6 peptide, or the TM7 control; heteromers, red puncta; nuclei, DAPI; scale bars, 10 µm. Quantification, percentage of positive cells; mean±SEM of 15 fields per condition from five mice. (L) Normalized oEPSC amplitude during DAMGO (1 µM) in IPN neurons from Gpr151-Cre mice treated with the GPR151 TM7 (gray; n=5 cells, 3 mice) or TM6 (red; n=7 cells, 3 mice) peptide (4 µM). Traces, Figure S2. Statistical tests, test statistics and p values for all panels are given in Table S1.

Basal mEPSC frequency was higher in Gpr151-KO than in WT slices, as previously reported^27^, and oxycodone reduced it in WT but not in Gpr151-KO slices (Figure 6D). The deficit was not a general loss of potentiation: baclofen (1 µM), which also potentiates MHb–IPN transmission^24,25^, potentiated oEPSCs in both genotypes (Figure 6E). Ni²^+^ (50 µM) or the CaV2.3 blocker SNX-482 (100 nM) prevented DAMGO-induced potentiation in control slices (Figure 6F), and DAMGO did not detectably alter the PPR in either genotype (Figures S1 and S2).

We next asked whether GPR151 enables the potentiation by forming a heteromer with MOR. In complemented donor–acceptor resonance energy transfer (CODA-RET), complementation of receptor-fused luciferase fragments generates a BRET donor whose transfer to Gαi-YFP reports agonist-driven changes within the receptor–G-protein complex (Figure 6G). Morphine elicited a greater maximal response from MOR-nRLuc/GPR151-cRLuc than from MOR-nRLuc/MOR-cRLuc pairs, indicating that GPR151 alters the configuration of the MOR–Gαi complex.

To map the interfaces, we combined bimolecular fluorescence complementation (BiFC), in which protomers carrying complementary YFP fragments fluoresce upon association, with cell-penetrating peptides corresponding to each transmembrane helix (TM1–TM7) of either receptor. MOR–MOR complementation was sensitive to MOR TM5 and TM6 peptides, and this sensitivity shifted to TM4 and TM5 when untagged GPR151 was co-expressed (Figure 6H), whereas GPR151–GPR151 complementation was sensitive to GPR151 TM4 and TM5 peptides whether or not MOR was present (Figure 6I), and MOR–GPR151 complementation was sensitive to TM5 and TM6 peptides from either receptor (Figure 6J). These patterns favor a tetrameric heteromer in which GPR151 association reorganizes MOR–MOR contacts, with TM5 and TM6 forming the heteromeric interface.

The same peptides acted on endogenous receptors: in MHb tissue, GPR151 TM5 and TM6 reduced the percentage of cells with MOR–GPR151 PLA puncta, whereas the TM7 control did not (Figure 6K), demonstrating heteromers in situ.

Finally, the GPR151 TM6 peptide (4 µM) prevented DAMGO-induced potentiation of MHb–IPN transmission, whereas potentiation remained intact with the TM7 control (Figure 6L). Deletion of Gpr151 and disruption of the heteromer therefore both abolish opioid potentiation.

### SNAP-398299 is a first-in-class inverse agonist of GPR151 that attenuates opioid potentiation and increases opioid self-administration

GPR151 is an orphan class-A GPCR whose transmembrane domain is most closely related to the galanin receptors, yet galanin-dependent activation has never been confirmed. Maximum-likelihood phylogeny placed GPR151 inside the galanin receptor clade as a sister taxon to Gal2R/Gal3R (Figure 7A); ConSurf rates mapped onto the GPR151 structure (PDB: 9W3L) show a conserved intracellular signaling core against a variable extracellular ligand-recognition region (Figure 7B), and superposition with Gal1R (PDB: 7WQ3) places the GPR151 N-terminus where galanin binds, with the shared GYL motif preserved (Figure 7C). Sequence logos across TM2, TM3, TM6 and TM7 nonetheless revealed divergence at key binding-cavity positions (Figure 7D).

**Figure 7:**
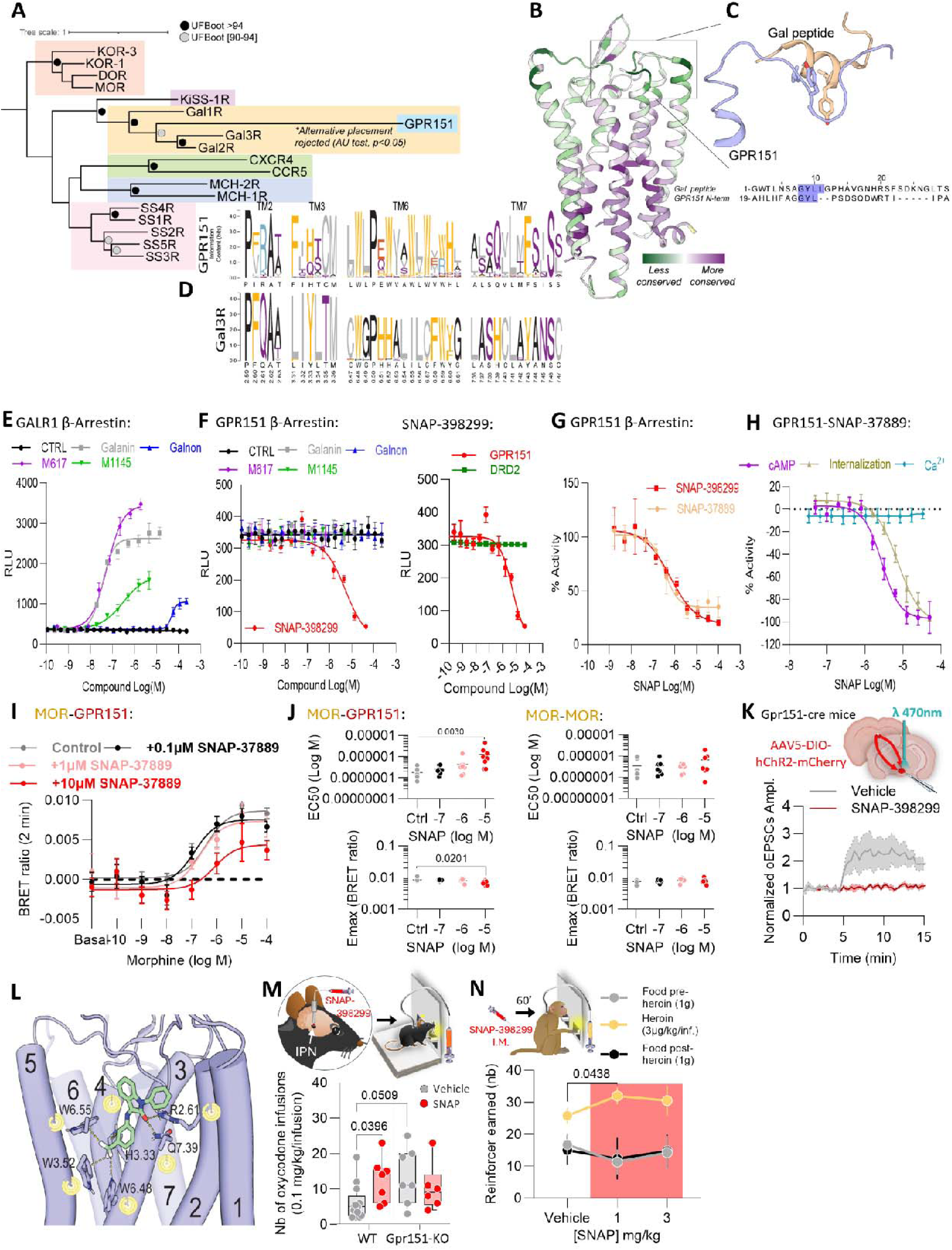
SNAP-398299 is a first-in-class inverse agonist of GPR151 that attenuates opioid potentiation and increases opioid self-administration. (A) Maximum-likelihood phylogeny of GPR151 among related human class A peptide GPCRs, including GALR1–GALR3. Node circles, Ultrafast Bootstrap support (black, >94%; gray, 90-94%). Despite its long branch, placement of GPR151 within the galanin receptor clade was validated by the approximately unbiased test (pAU=1.000). (B) Cryo-EM structure of GPR151 from the GPR151–Nb6 complex (PDB: 9W3L^59^), colored by ConSurf conservation, from less (green) to more conserved (purple). (C) Superposition (top) and local sequence alignment (bottom) of the GPR151 N-terminal region (blue; PDB: 9W3L) and galanin from the Gal1R–Gi complex (orange; PDB: 7WQ3). (D) Sequence logos (bits) across GPR151 (top) and GALR3 (bottom) orthologues at selected binding-cavity positions in TM2, TM3, TM6 and TM7 (Ballesteros–Weinstein numbering). (E-F) β-arrestin recruitment at GALR1 (E) and GPR151 (F) with galanin, galnon, M1145 and M617. (F) also compares SNAP-398299 on basal recruitment in GPR151- and DRD2-expressing cells: SNAP-398299 reduced the GPR151 signal, with no reduction in the DRD2 control. Mean±SD of four independent experiments. (G) Concentration-dependent inhibition of basal β-arrestin recruitment by SNAP-398299 and SNAP-37889 in GPR151-expressing cells in a second cellular background; percentage activity. (H) SNAP-37889 in orthogonal assays in GPR151-expressing cells: forskolin-stimulated cAMP (HTRF, Gi/o mode), receptor internalization and calcium mobilization. SNAP-37889 increased cAMP accumulation and reduced internalization, with no detectable calcium mobilization. HTRF detection is competitive, so the downward cAMP curve represents increased cAMP. Mean±SD of three independent experiments. (I) Morphine-induced CODA-RET responses in cells expressing MOR–GPR151 complexes, under control conditions and after pretreatment with 0.1, 1 or 10 μM SNAP-37889; BRET ratio at 2 min. (J) Morphine concentration–response parameters from (H): EC50 and Emax for MOR–GPR151 complexes and MOR–MOR homomer controls following treatment with SNAP-37889. (K) SNAP-398299 prevents DAMGO-induced modulation of optogenetically evoked responses at MHb–IPN synapses of *Gpr151-Cre* mice. Traces, Figure S2. (L) Representative poses of SNAP-37889 bound to GPR151, from three independent 1-μs unbiased molecular dynamics replicas. (M) Oxycodone infusions earned (0.1 mg/kg/infusion) after intra-IPN vehicle or SNAP-398299 in WT and *Gpr151*-KO mice. Box, median; whiskers, min to max. (N) Systemic SNAP-398299 on heroin self-administration (3 µg/kg/infusion) and food-maintained responding in rhesus monkeys (n=3). Statistical tests, test statistics and p values for all panels are given in Table S1.

We therefore screened galanin receptor ligands at GPR151. Galanin, galnon, M617 and M1145 all elicited β-arrestin recruitment in GALR1-expressing cells (Figure 7E), but none altered basal recruitment in GPR151-expressing cells, with one exception: the GALR3 antagonist SNAP-398299 produced a concentration-dependent reduction in the basal signal, absent in DRD2-expressing controls (Figure 7F). SNAP-37889 and its more soluble analogue SNAP-398299 both reduced basal β-arrestin recruitment in a second GPR151-expressing background, consistent with inverse agonism (Figure 7G). SNAP-37889 also increased forskolin-stimulated cAMP accumulation, as expected from relief of constitutive Gi/o inhibition, and reduced receptor internalization, with no detectable calcium mobilization (Figure 7H).

SNAP-398299 (10 µM) reduced the maximal morphine-induced BRET response and shifted the concentration–response curve rightward in the MOR–GPR151 pair but not in the MOR–MOR control (Figures 7I and 7J), indicating that SNAP-sensitive GPR151 activity sets both the magnitude and the apparent potency of the morphine response. In slices, DAMGO potentiated oEPSCs under vehicle but not with SNAP-398299 (Figure 7K), reproducing the loss of potentiation after Gpr151 deletion (Figure 6B).

Docking and molecular dynamics models of SNAP-37889 bound to GPR151 (Figure 7L) show a stable pose within the upper transmembrane bundle beneath the N-terminal segment, the carbonyl group hydrogen-bonding with R2.61 and Q7.39 and the trifluoromethyl-phenyl group accommodated in an aromatic network formed by H3.33, W6.48, W6.52 and W6.55.

Intra-IPN SNAP-398299 increased the number of oxycodone infusions earned by wild-type mice but had no further effect in Gpr151-KO mice (Figure 7M), at the same unit dose (0.1 mg/kg/infusion) at which chemogenetic activation reduced intake and *Gpr151* deletion increased it. Local pharmacological inhibition therefore reproduced the genetic deletion and opposed the chemogenetic activation.

Finally, in rhesus monkeys, systemic SNAP-398299 increased the number of heroin reinforcers earned, significantly at 1 mg/kg, without altering food-maintained responding in the same sessions (Figure 7N). GPR151 is therefore required for both the paradoxical potentiation and the canonical inhibitory actions of MOR at MHb→IPN synapses, and SNAP-398299 reproduces the synaptic and behavioral phenotypes of Gpr151 deletion.

## DISCUSSION

Opioid exposure recruits distributed networks whose activity changes with time and treatment history^34,35^, including circuits that regulate the balance between reward and aversion^28^. Our findings connect these network-level responses to local receptor organization: GPR151–MOR association supports compartment-specific opioid facilitation and contributes to the regulation of intake.

Exposure history, concentration and cellular compartment emerge as interacting determinants of responsiveness. Low opioid concentrations accelerate MHb pacemaking whereas higher concentrations suppress it; low-dose oxycodone increased MHb cFos but reduced it in the IPN; and opioid application suppressed miniature transmission yet potentiated optogenetically evoked responses. Somatic activity, transmitter release and evoked IPN responses are therefore distinct readouts that need not change in parallel, and withdrawal reveals a circuit altered by prior exposure rather than a simple reversal of acute drug effects^36^.

*GPR151* deletion alters distinct behavioral responses to opioids in different ways. It preserves oxycodone place preference at lower doses but blunts locomotor sensitization, reduces the persistence of antinociception, and lowers the exposure threshold for precipitated withdrawal aversion, whereas MOR deletion from β4-expressing MHb neurons preserves opioid place preference while reducing withdrawal signs and aversion^37^, so GPR151 loss does not simply reproduce MOR loss. State dependence extends to network recruitment: chemogenetic activation reduced habenula–IPN connectivity and connections with the VTA and midbrain reticular nucleus (Figure 2), in a region where human imaging reports increased relative blood flow during precipitated opioid withdrawal^38^, a regional convergence across species rather than evidence of equivalent cellular mechanisms.

Our molecular atlas identifies overlapping GPR151 and MOR expression in ventrolateral MHb and HbX, extending descriptions of habenular subtypes and of the MHb–LHb border population^33,39,40^. Exposure-associated *Gpr151* changes despite stable *Oprm1* suggest altered receptor partnership, but require protein-level confirmation.

Habenular output depends on both the number of action potentials emitted by MHb neurons and the glutamate released per action potential, and opioids can influence these processes in opposite directions. At the soma MOR produces the canonical Gi/o response, whereas at the presynaptic terminal, GPR151-MOR association supports potentiation involving Cav2.3 channels and facilitates release, as Ni²⁺ and SNX-482 both abolish the potentiation. MOR-mediated inhibition in postsynaptic IPN neurons adds another distinct form of opioid modulation. Photostimulation activates MHb terminals with a defined stimulus pattern, allowing opioid effects on terminal transmission to be examined without relying on spontaneous MHb firing. Oxycodone potentiates these evoked responses while suppressing miniature transmission, indicating that opioid modulation differs between these modes of release. This facilitation of MHb transmission contrasts with opioid-mediated inhibition of substance-P inputs to the IPN^15,16^. Genetic deletion, inverse agonism and interface-directed interference each establish a requirement for GPR151, so GPR151–MOR heteromerization helps determine the nature, rather than the magnitude, of opioid modulation. GABA_B_ receptors provide another example of an inhibitory GPCR that facilitates transmission in this pathway, through CaV2.3-dependent calcium entry and activity-dependent vesicle recruitment^23–25^, and preserved baclofen potentiation in Gpr151-KO slices argues against a general loss of synaptic facilitation. GPR151’s Gαo1 signaling and its localization near active zones suggest roles in calcium entry and vesicle recruitment, although the mechanism remains unresolved^27^. Higher basal mEPSC frequency and the absence of detectable oxycodone-induced suppression in Gpr151-KO slices further suggest that GPR151 regulates both basal release and opioid modulation. We therefore favor a model in which GPR151–MOR association regulates the availability or recruitment of synaptic vesicle pools for evoked release, rather than a switch in MOR G-protein coupling. This interpretation remains to be tested directly, and altered coupling has not been excluded.

Understanding opioid harm requires distinguishing circuits that regulate consumption from those that determine physiological toxicity. Fatal overdose primarily reflects respiratory suppression, but reduced sensitivity in intake-controlling pathways may encourage consumption. Nicotine provides a precedent for separating mechanisms that promote consumption from those that constrain it^41^. The CHRNA5 rs16969968 risk variant reduces α5-containing receptor function and is associated with dependence and weaker nicotine aversion, while habenular α5 signaling limits intake in mice^42–45^, and Gpr151-KO mice likewise show reduced locomotor sensitivity to nicotine and increased intake^27^. Cell-specific receptor expression can also separate opposing motivational effects: selective restoration of β2-containing nicotinic receptors in VTA dopamine or GABA neurons dissociates conditioned nicotine aversion and reward^46^. Together, our synaptic and behavioral findings support a model in which GPR151-dependent opioid facilitation contributes to a circuit brake on intake. Whether loss of this potentiation directly mediates increased consumption remains to be established.

Receptor partners offer an alternative to blocking MOR directly. GPR139 opposes MOR-mediated inhibition through Gq/11 signaling and GPR88 inhibits MOR through a TM6-dependent interaction, whereas GPR151 supports terminal facilitation^47,48^. MOR–DOR heteromers provide a further example of how receptor association can alter signaling, including β-arrestin-dependent ERK activation^49^. Alongside partnerships involving KOR, cannabinoid and galanin receptors, these findings illustrate the diversity of mechanisms through which receptor partners shape MOR function and suggest opportunities for heteromer-selective modulation^50^.

SNAP-37889 and SNAP-398299 provide tools to probe MOR–GPR151 function and a starting point for ligand development. SNAP-398299 reduced the magnitude and apparent potency of morphine responses in the MOR–GPR151 assay, raising the possibility that stabilizing an inactive GPR151 conformation constrains the MOR response within the heteromer. The finding that inverse agonism increases intake motivates testing whether enhancing GPR151-dependent function can reduce consumption; comparing agonists, positive modulators and association-stabilizing ligands would test this directly.

Future studies will need to establish when endogenous opioids recruit this GPR151-dependent synaptic potentiation. Genetically encoded opioid sensors offer a means to monitor local opioid signaling dynamics^51^, while photoswitchable MOR agonists provide complementary tools for temporally and spatially controlled receptor activation^52^. Endogenous opioids can also act through other mechanisms, as shown by enkephalin-induced disinhibition through DOR in MOR-rich striatal patches^53^). The IPN also contains proenkephalin-expressing neurons and enkephalin immunoreactivity^54,55^, providing a potential local source of endogenous opioids. Understanding how opioids limit their own intake therefore requires considering not only where MOR is expressed, but also the receptor partners that shape its function.

### Limitations of the study

Our datasets sample different RNA pools: snRNA-seq measures nuclear transcripts, and intronless transcripts such as *Gpr151* cannot benefit from intronic reads^56^, so low detection does not establish absence, whereas TRAP-seq enriches ribosome-associated mRNAs from targeted populations. Differences in detection across datasets may therefore reflect method rather than biology, the few pooled TRAP-seq samples limit the interpretation of negative findings, and our spatial data establish anatomical patterns rather than exposure-dependent abundance.

Therapeutic implications remain open: that inverse agonism increases intake does not show that enhancing GPR151 function reduces it. Both SNAP compounds also act at GAL3, and the absence of an additional effect in Gpr151-KO mice supports target engagement in our intra-IPN assay without establishing selectivity elsewhere; the predicted binding contacts are unvalidated. *GPR151*’s reported roles in neuropathic pain also raise the possibility that targeting it alters pain processing^57,58^. Candidate ligands must ultimately reduce excessive intake while preserving analgesia and without increasing aversion or withdrawal; establishing that balance, rather than simply raising or lowering MOR signaling, is the next therapeutic test.

Most experiments were performed in male mice. In oxycodone self-administration, males earned more infusions than females, but the effect of *Gpr151* deletion did not differ between sexes. Synaptic recordings included both sexes and showed no sex difference, whereas TRAP datasets pooled sexes. The remaining circuit and molecular experiments, as well as the monkey experiments, were performed in males, limiting generalization across sexes.

## RESOURCE AVAILABILITY

### Lead contact

Further information and requests for resources and reagents should be directed to and will be fulfilled by the lead contacts Inés Ibañez-Tallon and Paul J. Kenny.

### Materials availability

- This study did not generate new unique reagents.
- Transmembrane peptides and CODA-RET cDNA generated in this study are available from the lead contact without restriction.

### Data and code availability

⍰ Single-cell RNA-seq data have been deposited at GEO at GEO: accession number and are publicly available as of the date of publication.
⍰ Microscopy data reported in this paper will be shared by the lead contact upon request.
⍰ All original code has been deposited at Zenodo at [DOI] and is publicly available as of the date of publication.
⍰ Any additional information required to reanalyze the data reported in this paper is available from the lead contact upon request.

## ACKNOWLEDGMENTS

This work was supported by the National Institute on Drug Abuse (grant UG3DA048385 to P.J.K., I.I.-T., and T.M.K) and The Fisher Center for Alzheimer’s Research Foundation (to I.I.-T.). S.F. was supported in part by the Intramural Research Program of the National Institutes of Health (NIH; DA058639). Work by L.P., M.C.-J., and B.C.-M. was supported by the Spanish Ministry of Economy and Innovation with FEDER funds (PID2022-140912OB-I00) and the Generalitat de Catalunya (2021 SGR 00304). B.C.-M. was supported by an FI-STEP fellowship (2025STEP00430), and M.C.-J. was supported by an FPI fellowship (PREP2022-000535). We acknowledge the computing resources provided at MareNostrum and the technical support provided by the Barcelona Supercomputing Center (BCV-2025-3-0016). E.M. was supported by the Ministerio de Ciencia, Innovación y Universidades (MICIU/AEI/10.13039/501100011033), with FEDER funds (EU; PID2023-146914OB-I00). Additional funding was provided by the Agence Nationale de la Recherche (ANR-23-CE16-0016 and ANR-24-CE37-3736 to E.D.), the Institut pour la Recherche en Santé Publique (SPAV1-22-018 and CAD-V126–002 to E.D.), CEFIPRA (TONE grant to E.D.), the NIH (DA005010 and DA048796 to B.L.K.), the Canada Fund for Innovation, and the Canada Research Chairs program (to E.D. and B.L.K.). Additional support was provided by the National Center for Advancing Translational Sciences, NIH, and the NIH Helping to End Addiction Long-term (HEAL) Initiative, an NIH-wide effort to speed scientific solutions to stem the national opioid public health crisis.

The contributions of the NIH authors are considered Works of the U.S. Government. The findings and conclusions presented in this article are those of the authors and do not necessarily reflect the views of the NIH or the U.S. Department of Health and Human Services.

## AUTHOR CONTRIBUTIONS

Conceptualization, L.T., E.D., L.P., S.F., P.B., T.M.K., B.L.K., P.J.K., and I.I.-T.; methodology, M.S., K.T.C., M.T.N., S.F.-S., X.H., H.Z., S.P., T.G.Y., L.Y., and P.B.; investigation, L.T., K.P., C.F., L.W., J.W., E.M., M.S., B.A.-F., F.A., K.T.C., C.A.P., D.Le., A.C.W.S., S.M.L., C.W., N.S.C., D.Li., C.C., M.C.J., Y.H., J.C., P.B., P.J.K., and I.I.-T.; formal analysis, L.T., K.P., C.F., L.W., J.W., E.M., M.S., B.A.-F., K.T.C., D.B., C.A.P., D.Le., A.C.W.S., A.C., N.S.C., M.C.J., J.C., and I.I.-T.; data curation, L.T. and D.B.; software, D.B.; visualization, L.W., L.T., M.S., A.C., and M.C.J.; writing—original draft, L.T., P.J.K., and I.I.-T.; writing—review & editing, L.T., K.P., C.F., L.W., E.M., M.S., B.A.-F., K.T.C., C.A.P., B.L.K., E.D., L.P., S.F., and P.B.; funding acquisition, B.L.K., P.J.K., T.M.K and I.I.-T.; resources, E.M., K.T.C., S.F.-S., X.H., H.Z., S.P., T.G.Y., L.Y., and T.M.K.; supervision, T.C., J.B., B.L.K., E.D., L.P., S.F., P.B., T.M.K., P.J.K., and I.I.-T.; project administration, L.T., P.J.K., and I.I.-T.

## DECLARATION OF GENERATIVE AI AND AI-ASSISTED TECHNOLOGIES

During the preparation of this manuscript, the authors used Perplexity for language editing and to improve clarity and readability. After using this tool, the authors reviewed and edited the content as needed and take full responsibility for the content of the publication.

## SUPPLEMENTAL INFORMATION

**Document S1. Figures S1 and S2.**

Figure S1. Paired-pulse representative traces in *Gpr151*-KO slices, related to Figure 6. Representative pairs of optically evoked EPSCs recorded from IPN neurons at baseline and during drug application, in slices from *Gpr151-Cre* (Control) and *Gpr151-Cre;Gpr151*-KO (*GPR151*-KO) mice: DAMGO (1 µM) and oxycodone (10 µM), related to Figure 6B; baclofen (1 µM), related to Figure 6E. Two light pulses were delivered at the interval used for the paired-pulse ratio. Scale bars, 100 pA and 50 ms.

Figure S2. Paired-pulse representative traces under pharmacological blockade, related to Figures 6 and 7. Representative pairs of optically evoked EPSCs recorded from IPN neurons of *Gpr151-Cre* mice at baseline and during DAMGO (1 µM), in the presence of SNAP-398299 (related to Figure 7K), Ni²+ (50 µM) or SNX-482 (100 nM) (related to Figure 6F), or the GPR151 TM7 or TM6 peptide (4 µM; related to Figure 6L). Scale bars, 100 pA and 50 ms.

**Table S1**. Statistical analyses, related to Figures 1–7. Test, comparison, test statistic and p value for every analysis reported in the study, listed by figure panel.

**Table S2**. Regions of interest used for resting-state functional connectivity analysis, related to Figure 2. Full names and abbreviations of the 25 regions of interest.

**Table S3**. Ranking of the 300 region pairs by baseline-adjusted effect size, related to Figure 2. All 300 region pairs ranked by baseline-adjusted Hedges’ d (hM3Dq versus mCherry, 15–29 min), with the habenular and interpeduncular edges indicated.

## STAR★METHODS

### KEY RESOURCES TABLE

The items in the key resources table (KRT) must also be reported alongside the description of their use in the method details section. Literature cited within the KRT must be included in the references list. Please **do not edit the headings or add custom headings or subheadings** to the KRT. We highly recommend using RRIDs (see https://scicrunch.org/resources) as the identifier for antibodies and model organisms in the KRT. To create the KRT, please use the template below or the <u>KRT webform</u>. See the more detailed <u>Word table template</u> document for examples of how to list items.

| **REAGENT or RESOURCE** | **SOURCE** | **IDENTIFIER** |
|---|---|---|
| **Antibodies** |  |  |
| Rabbit polyclonal anti-c-Fos (1:1000, iDISCO+) | Synaptic Systems | Cat# 226-003 |
| Rabbit polyclonal anti-c-Fos (1:2000, IHC) | Synaptic Systems | Cat# 226008 |
| Goat polyclonal anti-GPR151 (1:500, IF) | Santa Cruz Biotechnology | RRID:AB_2113821 |
| Rabbit polyclonal anti-mu opioid receptor (1:1000, IF) | Immunostar | RRID:AB_10730727 |
| Mouse monoclonal anti-MOR (1:200, PLA) | Invitrogen | Cat# 677014 |
| Rabbit anti-GPR151 (1:200, PLA) | Sigma-Aldrich | Cat# SAB4500418 |
| Anti-GFP monoclonal antibodies 19C8 and 19F7 (TRAP) | Memorial Sloan-Kettering Monoclonal Antibody Facility | Htz-GFP-19F7 and Htz-GFP-19C8; bioreactor supernatant purity. |
| Donkey anti-rabbit IgG, Alexa Fluor 790 (1:1000) | Invitrogen | Cat# A11374 |
| Donkey anti-rabbit IgG, Alexa Fluor 488 (1:400) | Invitrogen | Cat# A-21206 |
| Donkey anti-goat IgG, Alexa Fluor 488 (1:500) | Invitrogen | Cat# A-11055 |
| Donkey anti-rabbit IgG, Alexa Fluor 594 (1:500) | Invitrogen | Cat# A-21207 |
| **Bacterial and virus strains** |  |  |
| AAV5-EF1a-DIO-hChR2(H134R)-mCherry | Addgene | Cat# 20297-AAV5 |
| AAV8-hSyn-DIO-hM3D(Gq)-mCherry | Addgene | Cat# 44361-AAV8 |
| AAV8-hSyn-DIO-mCherry | Addgene | N/A |
| AAVrg-hSyn-DIO-hM3D(Gq)-mCherry (7x10^12 vg/mL) | Addgene | Cat# 44361-AAVrg |
| AAVrg-hSyn-DIO-mCherry (7x10^12 vg/mL) | Addgene | Cat# 50459-AAVrg |
| AAV5-CAG-FLEX-Gcamp6m.WPRE.SV40 | Addgene | Cat# 100839-AAV5 |
| AAV1-GFP-U6-m-GPR151-shRNA | Vector biolab | Cat# 260594-shAAV |
| AAV1-GFP-U6-scrmb-shRNA | Vector biolab | Item 70004 |
| AAV-Gpr151 (re-expression) | Vector biolab, customized | N/A |
| **Chemicals, peptides, and recombinant proteins** |  |  |
| Oxycodone hydrochloride | Sigma-Aldrich | Cat# O1378 |
| Naloxone hydrochloride | Cayman Chemical | Cat# 15594 |
| Heroin (diacetylmorphine) | National Institute on Drug Abuse (NIDA Drug Supply Program) | N/A |
| DAMGO | Tocris Bioscience | Cat# 1171 |
| Baclofen | Tocris Bioscience | Cat# 0796 |
| Clozapine-N-oxide (CNO) | Enzo Life Sciences | BML-NS105 |
| SNAP-37889 | NCATS | N/A |
| SNAP-398299 | NCATS | N/A |
| Galanin, galnon, M617, M1145 | Tocris | Tocris |
| Tetrodotoxin (TTX) | Tocris Bioscience | Cat# 1078 |
| Picrotoxin | Tocris Bioscience | Cat# 1128 |
| SNX-482 | Alomone labs | Cat# RTS-500 |
| TAT-conjugated MOR and GPR151 TM peptides (TM1-TM7, 4 uM) | Genemed Synthesis Inc. (San Antonio, TX, USA) | custom-prepared at the UPF and CSIC core facilities (Barcelona, Spain). Sequences in METHOD DETAILS |
| Coelenterazine H | PJK Biotech GmbH | Cat# 102182 |
| Cycloheximide | Sigma-Aldrich | Cat# C7698 |
| Dynabeads MyOne Streptavidin T1 | Invitrogen | Cat# 65601 |
| Biotinylated Protein L | Fisher Scientific | Cat# PI-29997 |
| Lipofectamine 2000; hygromycin B | Invitrogen | Cat# 11668019 and 10687010 |
| **Critical commercial assays** |  |  |
| RNAscope Multiplex Fluorescent Reagent Kit v2 | Advanced Cell Diagnostics | Cat# 323110 |
| TSA Vivid Fluorophore 570 | Advanced Cell Diagnostics | Cat# 323273 |
| TSA Vivid Fluorophore 650 | Advanced Cell Diagnostics | Cat# 323272 |
| Duolink In Situ Red Starter Kit Mouse/Rabbit | Sigma-Aldrich | Cat# DUO92101 |
| PathHunter detection reagent | Eurofins DiscoverX | Cat# 93-0001M |
| HTRF cAMP Gs Dynamic kit | Cisbio | Cat# 62AM4PEB |
| Nano-Glo HiBiT Extracellular Detection System | Promega | Cat# N2420 |
| Screen Quest Calbryte-520 calcium dye | AAT Bioquest | Cat# 36319 |
| Chromium Single Cell 3' Gene Expression kit | 10x Genomics | Cat#1000121 |
| Visium HD Spatial Gene Expression kit | 10x Genomics | Cat#1000120 |
| Revelo RNA-Seq High Sensitivity Core Module | Tecan | Cat# 30201358 |
| RNeasy MinElute Cleanup Kit | Qiagen | Cat# 74204 |
| Bradford protein assay kit | Bio-Rad | Cat# 5000201 |
| **Deposited data** |  |  |
| Single-nucleus RNA-seq, habenula | This paper | GitHub |
| Visium HD spatial transcriptomics, habenula | This paper | GitHub |
| TRAP RNA-seq, *Gpr151-Cre* and ChAT-bac;TRAP | This paper | GitHub |
| Original code | This paper | GitHub |
| Whole-brain iDISCO+ c-Fos dataset (reanalyzed) | Smith et al., 2024 | https://www.science.org/doi/10.1126/science.adn0886 |
| Cryo-EM structure of GPR151 | Wang et al., 2026 | PDB: 9W3L |
| Galanin-bound Gal1R-Gi complex | PDB | PDB: 7WQ3 |
| AlphaFold model of human GPR151 | AlphaFold DB | AF-Q8TDV0-F1 |
| Allen Mouse Brain Connectivity template (2011) | Allen Institute | 150-um isotropic |
| **Experimental models: Cell lines** |  |  |
| Human: HEK-293T | Invitrogen | Cat# R70007 |
| Human: Flp-In HEK293 | Invitrogen | Cat# R75007 |
| Hamster: PathHunter CHO-K1 GPR151 beta-arrestin | Eurofins DiscoverX | Cat# 93-0381C2A |
| Hamster: PathHunter CHO-K1 GALR1 beta-arrestin | Eurofins DiscoverX | Cat# 93-0228C2 |
| Hamster: PathHunter CHO-K1 DRD2 beta-arrestin | Eurofins DiscoverX | Cat# 793-0579C2 |
| Hamster: MultiScreen CHO-K1 Galpha16/Gqi5 human GPR151 | Multispan | Cat# CG1181-1 |
| **Experimental models: Organisms/strains** |  |  |
| Mouse: C57BL/6J | The Jackson Laboratory | JAX stock #000664 |
| Mouse: B6.129P2-Gpr151tm1Dgen/J (*Gpr151*-KO) | The Jackson Laboratory (Deltagen) | JAX stock #005805 |
| Mouse: *Gpr151-Cre* | Kobayashi et al., 2013; gift from S. Itohara | MGI:5587996 |
| Mouse: Rosa26 EGFP-Rpl10a (TRAP reporter) | The Jackson Laboratory | JAX stock #022367 |
| Mouse: ChAT-ChR2-EYFP | The Jackson Laboratory | JAX stock #014546 |
| Mouse: ChAT-bac;TRAP | The Jackson Laboratory | IMSR_JAX:030250 |
| Rhesus monkey: Macaca mulatta, adult males | McLean Hospital, Harvard Medical School | N/A |
| **Oligonucleotides** |  |  |
| RNAscope probe Mm-*Gpr151* (channel C2) | Advanced Cell Diagnostics | Cat# 317321 |
| RNAscope probe Mm-*Oprm1* (channel C1) | Advanced Cell Diagnostics | Cat# 315841 |
| **Recombinant DNA** |  |  |
| pcDNA3.1-MOR-nYFP; pcDNA3.1-MOR-cYFP | This paper | N/A |
| pcDNA3.1-GPR151-nYFP; pcDNA3.1-GPR151-cYFP | This paper | N/A |
| pcDNA3.1(+)-MOR-nRluc8; MOR-cRluc8; GPR151-cRluc8 | This paper | N/A |
| Galphai1-Venus (Venus at position 91); Gbeta1; Ggamma2 | Gift from J. A. Javitch (Columbia University) | N/A |
| pcDNA5/FRT-HiBiT-GPR151 | This paper | N/A |
| pOG44 Flp recombinase expression vector | Invitrogen | Cat# V600520 |
| Human OPRM1 cDNA | cDNA Resource Center | Clone ID: OPRM1 |
| Human GPR151 cDNA | Gift from P. J. Kenny (Icahn School of Medicine at Mount Sinai) | N/A |
| **Software and algorithms** |  |  |
| GraphPad Prism 10 | GraphPad | RRID:SCR_002798 |
| QuPath | Bankhead et al., 2017 | RRID:SCR_018257 |
| Fiji / ImageJ | Schindelin et al., 2012 | RRID:SCR_002285 |
| Mini Analysis | Synaptosoft | RRID:SCR_002184 |
| Plexon Offline Sorter | Plexon | RRID:SCR_000012 |
| ClearMap | Renier et al., 2016 | RRID:SCR_017347 |
| CellBender v0.3.2 | Fleming et al., 2023 | RRID:SCR_022173 |
| Scrublet v0.2.3 | Wolock et al., 2019 | RRID:SCR_018098 |
| Scanpy | Wolf et al., 2018 | RRID:SCR_018139 |
| Harmony | Korsunsky et al., 2019 | RRID:SCR_022206 |
| Space Ranger v3.0.0 | 10x Genomics | RRID:SCR_023571 |
| Squidpy v1.6.5 | Palla et al., 2022 | RRID:SCR_022711 |
| cell2location v0.1.5 | Kleshchevnikov et al., 2022 | RRID:SCR_022716 |
| ANTs v2.3.4 | Avants et al., 2011 | RRID:SCR_004757 |
| AFNI | Cox, 1996 | RRID:SCR_005927 |
| SPM ArtRepair toolbox | Mazaika et al. | RRID:SCR_007037 |
| Nilearn | Abraham et al., 2014 | RRID:SCR_001362 |
| Brain Connectivity Toolbox | Rubinov & Sporns, 2010 | RRID:SCR_004841 |
| MATLAB (custom photometry scripts) | MathWorks | RRID:SCR_001622 |
| MAFFT v7 | Katoh & Standley, 2013 | RRID:SCR_011811 |
| IQ-TREE 2 and ModelFinder | Minh et al., 2020 | RRID:SCR_017254 |
| ConSurf server | Ashkenazy et al., 2016 | RRID:SCR_002320 |
| PyMOL | Schrodinger | RRID:SCR_000305 |
| GNINA | McNutt et al., 2021 | N/A |
| PACKMOL-Memgen | Schott-Verdugo & Gohlke, 2019 | N/A |
| AMBER26 (ff19SB, Lipid21, GAFF2, TIP3P) | Case et al. | RRID:SCR_016151 |
| cpptraj; MDAnalysis; GetContacts | Roe & Cheatham, 2013; Michaud-Agrawal et al., 2011 | N/A |
| Fusion Software (open field, dark-light box) | Omnitech Electronics | N/A |
| ViewPoint video tracking (EPM) | ViewPoint Behavior Technology | RRID:SCR_014494 |
| MedState Notation (monkey operant control) | Med Associates | N/A |
| **Other** |  |  |
| LaVision Ultramicroscope II light-sheet microscope | LaVision BioTec | N/A |
| Zeiss LSM700 and LSM880 confocal microscopes | Carl Zeiss | N/A |
| Multiclamp 700B amplifier | Molecular Devices | N/A |
| Fiber photometry system (465/405 nm) and optical fibers | Doric Lenses | N/A |
| 32-channel silicon probe A1x32-Edge-5mm-20-177 | NeuroNexus | N/A |
| Intan headstage and Plexon acquisition system | Intan Technologies; Plexon | N/A |
| 7T small animal scanner equipped with a Cryoprobe | BioSpec 70/30USR, Bruker | N/A |
| 1025-IBP-50 Small Animal Monitoring Gating System | SA Instruments | N/A |
| Operant conditioning chambers | Med Associates | N/A |
| Open field and dark-light box apparatus | Omnitech Electronics | N/A |
| FLIPR Tetra; ViewLux; EnVision plate readers | Molecular Devices; PerkinElmer | N/A |
| Mithras LB940 microplate reader | Berthold Technologies | N/A |
| Agilent 4200 TapeStation | Agilent | N/A |
| Illumina NovaSeq 6000 | Illumina | RRID:SCR_016387 |

### EXPERIMENTAL MODEL AND STUDY PARTICIPANT DETAILS

#### Ethical approval

All experimental procedures were approved by the Institutional Animal Care and Use Committee of the Icahn School of Medicine at Mount Sinai and of The Rockefeller University (protocol 23037-H), and were conducted in accordance with the NIH Guide for the Care and Use of Laboratory Animals. Resting-state fMRI and elevated plus maze experiments were performed at The McGill University in accordance with guidelines of the McGill University/Douglas Hospital Animal Care Committee and the Canadian Council of Animal Care. All experiments involving rhesus monkeys were approved by the Institutional Animal Care and Use Committee at McLean Hospital and were conducted in accordance with the Guidelines for the Care and Use of Mammals in Neuroscience and Behavioral Research (National Research Council, 2003).

#### Mice

##### Mouse lines

*Gpr151-Cre* mice (MGI:5587996) were generated by Kobayashi et al., 2013^60^ and were a gift from Dr. Shigeyoshi Itohara. *Gpr151*-KO mice (B6.129P2-Gpr151tm1Dgen/J, generated by Deltagen; JAX stock #005805), ChAT-ChR2-EYFP mice (JAX stock #014546), the Rosa26 TRAP reporter line (JAX stock #022367) and wild-type C57BL/6J mice (JAX stock #000664) were obtained from The Jackson Laboratory. For translating-ribosome affinity purification, *Gpr151-Cre*;TRAP and ChAT-bac;TRAP mice were generated on both *Gpr151* wild-type and *Gpr151*-KO backgrounds. All lines were maintained on a C57BL/6J background. Gpr151-Cre mice were genotyped by PCR as described in ^60^; all other lines were genotyped according to the protocols of the supplying repository. Experimental and control animals were littermates.

##### Housing

Mice were maintained on a 12 h/12 h light/dark cycle with food and water available ad libitum except where stated. The intersectional chemogenetic cohort was group-housed on a reversed light/dark cycle and tested during the dark phase; mice undergoing intravenous self-administration were single-housed after catheter implantation, and mice trained for food reinforcement were food-restricted to approximately 85% of free-feeding body weight.

##### Age and sex

All mice were adults at the time of testing. Male mice alone were used for cFos mapping and immunohistochemistry, cell-attached MHb recordings (C57BL/6J, 8-12 weeks), sEPSC and mEPSC recordings (C57BL/6J and *Gpr151*-KO, 8-12 weeks), fiber photometry (*Gpr151-Cre*, n=6), in vivo IPN electrophysiology (ChAT-ChR2-EYFP, n=5, >8 weeks), the intersectional chemogenetic behavioral battery and self-administration experiment (*Gpr151-Cre*, 2 months of age at the start), single-nucleus RNA sequencing (20 mice, ∼5 months) and Visium HD spatial transcriptomics (3 mice, ∼5 months). Both sexes were used for optogenetically evoked EPSCs and paired-pulse ratio (*Gpr151-Cre*, >5 weeks at surgery), for translating-ribosome affinity purification (11-14 weeks at the start) and for the *Gpr151*-KO oxycodone self-administration dose-response. RNAscope in situ hybridization was performed on one 2.8-month-old wild-type female and GPR151/MOR immunofluorescence on one 2-month-old wild-type male. The retrograde chemogenetic fMRI and elevated plus maze cohorts, the locomotor and place-conditioning cohorts, the AAV-shRNA knockdown and AAV-Gpr151 re-expression cohorts, the intra-IPN SNAP-398299 cohort and the proximity ligation assay all used adult male mice.

##### General surgery and postoperative care

Mice were placed in a stereotaxic frame on a heating pad. For intra-MHb delivery of Cre-dependent channelrhodopsin-2, mice were anesthetized with ketamine/xylazine (100 mg/kg and 10 mg/kg, i.p.). All other stereotaxic procedures, including intersectional and retrograde chemogenetic targeting, fiber photometry, acute in vivo electrophysiology, intra-IPN guide cannula implantation and jugular catheter implantation, were performed under isoflurane anesthesia (4% induction and 1.5-2% maintenance; 1-3% for cannula and catheter surgery). Mice were given the non-steroidal anti-inflammatory analgesic meloxicam (2-5 mg/kg, s.c.) together with a local lidocaine/bupivacaine block 20 min before induction of anesthesia, and meloxicam was continued once daily for 3 days after surgery. Ophthalmic ointment was applied to prevent corneal dehydration, the shaved incision site was disinfected with alternating Betadine and 70% ethanol, and depth of anesthesia was monitored throughout by absence of the hindpaw-pinch and corneal reflexes. Incisions were closed with Vetbond tissue adhesive and antibiotic powder (Neo-Predef with tetracaine) was applied to the wound. In vivo electrophysiology was a terminal, non-recovery procedure. Experiments began 6-8 weeks after intra-MHb AAV5-DIO-hChR2-mCherry injection, approximately 4 weeks after intra-MHb AAV8-DIO-hM3Dq-mCherry or AAV8-DIO-mCherry injection, approximately 4 weeks after retrograde AAVrg injection into the IPN, approximately 4 weeks after intra-habenular AAV5-CAG-FLEX-Gcamp6m.WPRE.SV40 injection and optical fiber implantation, at least 72 h after intra-IPN guide cannula implantation, and at least 2 days after jugular catheter implantation. Chronic indwelling jugular catheters were custom-made from silastic tubing as described ^61^, flushed daily with sterile 0.9% saline containing heparin (60 USP units/mL) and inspected for leaks or blockage after each session. Injection site accuracy was verified post hoc by mCherry or hM3Dq-mCherry expression and animals with misplaced injections were excluded; four mice were excluded from the rs-fMRI dataset because of susceptibility-induced distortion caused by cement implants.

#### Rhesus monkeys

Male rhesus monkeys (Macaca mulatta, adult males, 8-9 kg, n=3) were housed individually in stainless-steel chambers (64 x 64 x 79 cm) in a climate-controlled vivarium on a 12 h light/dark cycle (lights on at 6:00 a.m.). Water was continuously available and animals received High Protein Monkey Diet and fresh fruit daily in addition to food pellets earned during sessions. All subjects were surgically prepared with an indwelling jugular or femoral intravenous catheter and had previously served in studies of cocaine or heroin self-administration.

#### Cell lines

HEK-293T cells were used for bimolecular fluorescence complementation and complemented donor-acceptor resonance energy transfer assays. Flp-In HEK293 cells (Invitrogen) were used to generate stable lines expressing human GPR151 for cAMP accumulation and HiBiT internalization assays. PathHunter beta-arrestin CHO-K1 cell lines (Eurofins DiscoverX) expressing GPR151 (93-0381C2A), GALR1 (93-0228C2) and DRD2 (793-0579C2) were used for enzyme fragment complementation assays, and MultiScreen CHO-K1 Galpha16/Gqi5 cells stably expressing human GPR151 (Multispan, CG1181-1) for calcium mobilization assays.

#### Sex as a biological variable

Sex was included as a factor in the analysis of intravenous oxycodone self-administration. The number of infusions earned per animal was analysed by two-way ANOVA with sex and genotype as factors (n=29 mice). Males earned more infusions than females (F(1,25)=10.28, p=0.0037) and *Gpr151*-KO mice earned more than wild-type mice (F(1,25)=11.83, p=0.0021). The sex x genotype interaction was not significant (F(1,25)=1.38, p=0.25), indicating that the effect of *Gpr151* deletion on oxycodone intake did not differ detectably between males and females.

Both sexes were also used for optogenetically evoked EPSCs, where cells from male and female mice were pooled after verifying that the measures did not differ by sex, and for translating-ribosome affinity purification, where mice of both sexes were pooled within each immunoprecipitation, so that sex-specific effects cannot be resolved in that dataset. All remaining experiments were performed in male mice, which limits the generalizability of the synaptic, circuit and molecular findings to female mice.

## METHOD DETAILS

### Oxycodone doses

The prior whole-brain iDISCO+ screen used oxycodone at 5 mg/kg, i.p.^28^. This dose was selected because it reliably elicits reward-related behaviors, including conditioned place preference, in C57BL/6 mice^28,62^. For the cFos immunohistochemistry experiments reported here, the acute condition used 10 mg/kg, i.p. The escalating-dose regimen consisted of oxycodone administered i.p. twice daily in five steps (5, 10, 15, 20 and 30 mg/kg; 2–3 days per step) for 9 or 12 days depending on the cohort; the duration used for each experiment is given in the corresponding section. This paradigm follows established protocols for inducing physical opioid dependence and reliable naloxone-precipitated withdrawal in mice^63,64^. For ex vivo electrophysiology, bath concentrations were chosen to span a wide range of the oxycodone concentration–response relationship, using the Ki of oxycodone at the human MOR determined in a uniform binding assay (25.9 nM^65^) as a reference point: 100 nM (approximately four-fold the Ki, and therefore well below saturating levels) for recordings of spontaneous MHb firing, and 3 µM (more than two orders of magnitude above the Ki, and therefore expected to be saturating) for the corresponding high-concentration condition. Near-saturating concentrations were likewise used for synaptic recordings (10 µM; mEPSCs and optically evoked EPSCs in IPN neurons). A high systemic dose of oxycodone (30 mg/kg, i.p.) was used for habenula Fiber photometry recordings, chosen to fall within the range in which oxycodone suppressed spontaneous MHb firing ex vivo rather than the lower range associated with increased firing. For in vivo recordings of IPN unit activity evoked by optogenetic stimulation of cholinergic MHb terminals, a reduced systemic dose of oxycodone (1.6 mg/kg, i.p.) was used in this preparation because oxycodone produces dose-dependent respiratory depression in mice and opioids further reduce respiratory rate, and can precipitate apnoea, in rodents already anaesthetised with isoflurane; the resulting respiratory instability compromises prolonged single-unit recordings. For behavioral experiments, lower systemic doses were used. Locomotor activity was measured after oxycodone at 5 mg/kg, i.p., given on days 0, 1, 3 and 5 to assess the acute response and its sensitization; the AAV-shRNA knockdown and AAV re-expression cohorts were tested at 2.5 and 5 mg/kg, i.p. Conditioned place preference used an ascending series of 0.25, 0.5 and 2.5 mg/kg, i.p., one dose per week over three consecutive weeks. Naloxone-precipitated conditioned place aversion used a single oxycodone priming injection at 5 mg/kg, i.p., the starting dose of the escalating regimen. Intravenous self-administration used two ranges of unit doses in two separate cohorts: 0.1, 0.25 and 0.6 mg/kg/infusion in the chemogenetic experiment (Figure 2) and 0.06, 0.1, 0.18 and 0.3 mg/kg/infusion in the *Gpr151*-KO dose–response (Figure 8), both tested in ascending order. The 0.1 mg/kg/infusion unit dose is common to the two ranges and is also the dose used in the intra-IPN SNAP-398299 experiment; experimental details for each cohort are given in the corresponding sections. Naloxone was administered i.p. at 1 mg/kg to precipitate withdrawal for cFos mapping^63^, at 2 mg/kg to precipitate withdrawal prior to ex vivo slice preparation, at 2 mg/kg for acute reversal of oxycodone’s effects on IPN unit activity in vivo, and at 0.22 mg/kg for conditioned place aversion, approximately tenfold below the withdrawal-precipitating dose.

### Whole-brain iDISCO+ cFos mapping (reanalysis of Smith et al., 2024 dataset)

cFos+ cell densities across brain regions were extracted from a whole-brain iDISCO+ cFos dataset acquired as part of a previously published study from our group^28^. Briefly, wild-type male C57BL/6J mice (n=4 per group) were injected with saline or oxycodone (5 mg/kg) and perfused 120 min later; brains were post-fixed overnight at 4°C. Tissue clearing and c-Fos immunostaining were performed according to the iDISCO+ protocol^28,66^, using rabbit anti-c-Fos primary antibody (1:1000, Synaptic Systems Cat# 226-003) followed by AlexaFluor 790-conjugated anti-rabbit secondary antibody (1:1000, Invitrogen Cat# A11374). Cleared brains were imaged at 1.3× magnification on a LaVision Ultramicroscope II light-sheet microscope, and cFos+ cell coordinates were registered onto the Allen Brain Atlas using the ClearMap Python package^67^. For the present study, a subset of the brain regions reported in Smith et al. (2024)^28^ were re-analyzed with a focus on the medial habenula (MHb) and its associated network.

### cFos immunohistochemistry in the MHb and IPN

Male mice received an escalating-dose oxycodone regimen (5–30 mg/kg, twice daily, days 1–9) or saline injections on the same schedule. Acute oxycodone exposure was assessed following a single injection (10 mg/kg), and chronic exposure following the full 9-day escalating regimen. For naloxone-precipitated withdrawal experiments, oxycodone- or saline-treated mice received a final oxycodone (or saline) injection followed 30 min later by naloxone (1 mg/kg, i.p.) to precipitate withdrawal. Mice were perfused transcardially with PB 0.1M (10 mL) followed by 4% PFA (20 mL) 120 min post-injection, and brains were post-fixed overnight at 4°C in 4% PFA, washed three times in PBS, and coronal sections (40 µm) containing the MHb and IPN were cut on a vibratome and processed for cFos immunohistochemistry. Sections were blocked in donkey serum (5% in PBS-T 0.5%) and incubated with primary rabbit anti-cFos antibody (1/2000, Synaptic Systems #226008) overnight at 4°C, followed by incubation with a fluorescently conjugated secondary antibody (1/400, Invitrogen #A-21206) for 4 hours. Sections were mounted and imaged on a fluorescence microscope (Zeiss). cFos+ cells were quantified within the MHb and IPN (including subnuclei IPR, IPC, IPL, IPI, IPDM, and IF for the IPN) using QuPath and expressed as the number of cFos+ cells per slice, averaged across 2 sections per animal.

### Cell-attached recordings (MHb intrinsic activity)

Mice C57BL/6J, 8–12 weeks, males, were deeply anesthetized with isoflurane and decapitated. Brains were rapidly extracted, and coronal sections (300 µm) containing the MHb were cut using a Compresstome vibratome (Precisionary Instruments) in ice-cold, oxygenated (95% O₂/5% CO₂) sucrose-based cutting solution containing (in mM): 215 sucrose, 2.5 KCl, 1.6 Na₂HPO₄, 26 NaHCO₃, 4 MgSO₄, 1 CaCl₂ and 20 glucose. Slices were transferred to a holding chamber containing oxygenated artificial cerebrospinal fluid (aCSF; in mM: 120 NaCl, 3.3 KCl, 1.2 NaH₂PO₄, 26 NaHCO₃, 1 MgSO₄, 2 CaCl₂ and 11 glucose; pH 7.2, 300 mOsm) and allowed to recover at 35 °C for 40 min, then room temperature for ≥30 min before recording. Slices were transferred to a submersion recording chamber continuously perfused with oxygenated aCSF at RT (1 mL/min). MHb neurons were visualized using an upright Olympus BX51WI microscope equipped with differential interference contrast optics and infrared illumination. Spontaneous action potential firing was recorded in the loose cell-attached configuration in current-clamp mode (I = 0), gap-free, using borosilicate glass pipettes (2.5–3.5 MΩ) filled with aCSF, with a Multiclamp 700B amplifier (Molecular Devices).

Baseline firing frequency was recorded for 3 min before bath application of oxycodone (100nM or 3 µM, each applied to a separate set of cells) or aCSF alone (vehicle control) for 3 min. For each cell, firing frequency was averaged over 1 min of the baseline period and 1 min of drug application.

To determine whether chronic oxycodone exposure alters the response of MHb neurons to opioid receptor blockade, separate cohorts received an escalating-dose oxycodone regimen (10, 15, 20 and 30 mg/kg, i.p., b.i.d., 3 days per step, days 1–12; Chronic oxy) or saline injections on the same schedule (naive). On withdrawal day 1, 30 min after the final oxycodone or saline injection, mice from each cohort received a single injection of naloxone (2 mg/kg, i.p.) or saline, yielding four groups: chronic oxy/saline, chronic oxy/naloxone, chronic saline/saline and chronic saline/naloxone. Mice were sacrificed 15 min after this injection and slices were prepared immediately. No drug was present in the bath during these recordings, and firing frequency was averaged over 1 min per cell. Firing frequency was analyzed offline using template-based event detection in pClamp 10.3 (Molecular Devices); templates were generated from the average of 20 events and automated detections were verified manually. Mean firing rate was calculated per cell and compared before versus after drug application (bath experiments) or between groups (withdrawal experiments).

### Spontaneous and miniature excitatory postsynaptic currents (sEPSCs and mEPSCs) recordings

Mice C57BL/6J and GPR151-KO, 8–12 weeks, males, were deeply anesthetized with isoflurane and transcardially perfused with ice-cold, oxygenated (95% O2/5% CO2) dissection buffer (in mM: 2.5 KCl, 1.25 NaH2PO4, 25 NaHCO3, 7 MgCl2, 0.5 CaCl2, 25 glucose, 110 choline chloride, 11.6 sodium L-ascorbate, 3.1 sodium pyruvate). Brains were rapidly extracted, and coronal sections (250 µm) containing the IPN were cut using a vibratome in the same ice-cold cutting solution. Slices were transferred to a holding chamber containing oxygenated artificial cerebrospinal fluid (aCSF; in mM: 118 NaCl, 2.5 KCl, 1 NaH2PO4, 26 NaHCO3, 10 glucose, 1.3 MgCl2, 2.5 CaCl2) and allowed to recover at 35°C for 40 min, then room temperature for ≥30 min before recording. Whole-cell voltage-clamp recordings were made from IPN neurons using borosilicate glass pipettes (3-5 MΩ) filled with a cesium-based internal solution (in mM: 115 CsMeSO3, 2.5 MgCl2, 20 CsCl, 10 HEPES, 0.6 EGTA, 4 Na2-ATP, 0.4 Na3-GTP 10 Na-phosphocreatine; pH 7.2 with CsOH). mEPSCs were pharmacologically isolated by adding tetrodotoxin (TTX, 1 µM) and picrotoxin (PTX, 100 µM) to the aCSF to block action potential-dependent release and inhibitory currents, respectively. Neurons were held at −70 mV. mEPSC frequency and amplitude were detected and analyzed offline using Mini Analysis, with a detection threshold of 8 pA.

### Optogenetically evoked EPSCs and paired-pulse ratio (*Gpr151-Cre*)

*Gpr151-Cre* mice (C57BL/6J background) were used to selectively express channelrhodopsin-2 in Gpr151 Hb neurons. Mice (>5 weeks of age at surgery, males and females) were anesthetized with a ketamine/xylazine cocktail (100 mg/kg ketamine and 10 mg/kg xylazine, i.p., in a volume of 10 mL/kg), with supplementary ketamine at one third of the initial dose given as needed until the hindpaw-pinch reflex was absent. Then, they were placed in a stereotaxic frame on a heating pad. A Cre-dependent channelrhodopsin-2 virus (AAV5-EF1a-DIO-hChR2(H134R)-mCherry, Addgene, 20297-AAV5, total 4 injections, 200 nl per injection) was injected bilaterally into the medial habenula, two injections per hemisphere (AP -1.4 / DV -2.7 and AP -1.7 / DV -3.0 mm from bregma; ML +/-0.35-0.40 mm depending on AP level), 200 nl per site and 800 nl in total; the pipette was left in place for 5 min before slow withdrawal. Mice recovered for 6-8 weeks before slice preparation to allow for viral expression. Slices were prepared as described for mEPSC recordings. Gpr151 Hb axon terminals in the IPN were stimulated with blue light (470 nm) delivered through the microscope objective via an LED (CoolLED, pE-100, less than 10% intensity), with pulse duration of 3-5 ms. Light intensity was adjusted to evoke a stable oEPSC of approximately 50% of the maximal response and was held constant for the duration of each recording. Optically evoked EPSCs (oEPSCs) were recorded in whole-cell voltage clamp from IPN neurons held at −65 mV, using the same internal solution as above. Paired-pulse ratios were obtained by delivering two light pulses separated by an interstimulus interval of 100 ms and calculated as the ratio of the second to the first EPSC amplitude (S2/S1). Recordings were made at baseline (5 min) and following bath application of DAMGO (1 µM) or oxycodone (10 µM) for 10 min. Cells from male and female mice were pooled after verifying that they did not differ by sex.

### In vivo fiber photometry

*Gpr151-Cre* male mice (n = 5) received a unilateral injection of a Cre-dependent GCaMP6m virus (AAV-DJ-EF1α-DIO-GCaMP6m, Addgene, volume 500 nl) into the habenula (coordinates in mm: AP −1.65, ML +0.45, DV −2.82 from bregma). An optical fiber (custom-made, Doric) was implanted 200 µm above the injection site (coordinates in mm: AP −1.3, ML +0.55, DV −2.25 from bregma, 5° angle from midline). Mice recovered for approximately 4 weeks before recording to allow for viral expression. Photometry recordings were performed using a Doric system, with GCaMP6m excited by 465-nm (signal) and 405-nm (isosbestic control) LEDs, acquired at 12 kHz and down-sampled to 10.2 Hz for analysis. Each mouse was recorded in a single session, beginning with a pre-injection baseline period, followed by an intraperitoneal saline injection and then, 1.5 min later (range 25–135 s across mice), an intraperitoneal injection of oxycodone (30 mg/kg). Recordings continued for approximately 15 min after the oxycodone injection. Raw fluorescence signals were processed using custom MATLAB scripts. The control channel (F405, isosbestic point) was filtered by polyfit regression to generate a fitted control (F405c), and ΔF/F was calculated as (F465 − F405c)/F405. ΔF/F was then z-scored to the pre-injection baseline period at the start of the session, which served as a common reference for both injections; per-injection normalization was not used, because the period preceding the oxycodone injection was not at baseline. Traces were truncated at 880 s after the oxycodone injection, before an end-of-recording artifact present in four of five recordings. For quantification, mean z score was computed over 1-min windows ending 60, 300, 600 and 900 s after the oxycodone injection, over the 1 min immediately preceding it, and over the 1 min beginning at the saline injection. The saline window was excluded for one mouse in which oxycodone was administered 25s after that window began (saline window, n=4; all other windows, n=5). Windows were compared by a mixed-effects model (REML, Prism 10) with matching across mice and Šídák’s multiple comparisons against the pre-oxycodone window; the mixed-effects model was used rather than repeated-measures ANOVA because of the single missing value.

### In vivo electrophysiology in the IPN

ChAT-ChR2-EYFP mice (n = 5, males, >8 weeks of age) were anaesthetized with isoflurane (4% in O2 for induction, 1.5-2% for maintenance) and placed in a stereotaxic frame. A single incision was made in the scalp and a small burr-hole was drilled into the skull. Extracellular recordings were performed using a 32-channel silicon probe (NeuroNexus, A1×32-Edge-5mm-20-177) with an optical fiber attached, and coupled to an Intan headstage and a Plexon acquisition system. The probe was acutely lowered into the midbrain targeting the IPN using the following coordinates: anterior-posterior (AP) –3.63 mm from bregma, medial-lateral (ML) –0.68 mm from midline, dorsal-ventral (DV) –4.98 mm from brain surface, with the needle angled 9° to avoid the sagittal sinus. Signals were sampled at 40 kHz and high-pass filtered (2- or 4-pole Bessel filter, 250 Hz cutoff). Optogenetic identification of IPN units responsive to photostimulation of ChAT-positive MHb terminals (blue light, 50-ms pulses) was performed in every recording session (15min). Once stable optogenetically responsive units were identified, oxycodone (1.6 mg/kg, i.p.) or naloxone (2 mg/kg, i.p.) was administered, and unit activity was recorded continuously before (10min) and after injection (20 min). Spikes were detected by threshold crossing (800-µs waveform window, 200-µs pretrigger period) and sorted offline using the Valley Seeking algorithm in Plexon Offline Sorter, based on principal component features (PC1–PC3), followed by manual curation. Electrodes were left in place for the duration of the recording session (2h). For each unit, firing rate was binned (10min) across the pre- and post-injection recording period. Units were classified as showing significantly increased or decreased firing based on a one-sided t test comparing binned firing rate before versus after injection (p<0.05); units with p>0.05 in both directions were classified as unchanged.

### Retrograde chemogenetic targeting of IPN-projecting Gpr151+ MHb neurons: fMRI and anxiety-like behavior

#### Retrograde chemogenetic targeting of the Gpr151+ MHb→IPN projection

To manipulate Gpr151+ MHb neurons that project to the IPN, *Gpr151-Cre* mice (n=24) received stereotaxic injections into the IPN of a retrogradely-transported, Cre-dependent AAV encoding mCherry alone (AAVrg-hSyn-DIO-mCherry, control, 50459-AAVrg), the inhibitory DREADD hM4Di (AAVrg-hSyn-DIO-hM4D(Gi)-mCherry, 44362-AAVrg), or the excitatory DREADD hM3Dq (AAVrg-hSyn-DIO-hM3D(Gq)-mCherry, 44361-AAVrg) (coordinates from bregma: AP: -3,12 (the AP coordinates were proportionally adjusted based on the measured bregma-to-lambda distance, using 4.2 mm as the reference distance), ML : 0,9, DV -4,75 and - 4,71, angle10°; volume 500 nL (250 nL at -4.71 and 250nL at -4,75), titer 7×10^12 vg/mL, provider: Addgene). Mice were allowed to recover from surgery for approximately 4 weeks, sufficient time for retrograde transport and transgene expression, before experiments began. Viral targeting was assessed post hoc by examination of mCherry fluorescence in coronal brain sections. For rs-fMRI experiments, final group sizes were mCherry control, n=8; hM4Di, n=8; and hM3Dq, n=10. A total of 1 control, 2 hM4Di and 1 hM3Dq mice were excluded from the rs-fMRI dataset due to localized B0 field inhomogeneities and susceptibility-induced image distortions caused by cement implants. For elevated plus maze testing, mice were assigned to mCherry control (n=24) or hM3Dq (n=24) groups.

#### Resting-state fMRI data acquisition

Resting-state fMRI was performed on a 7-T small-animal scanner (BioSpec 70/30 USR, Bruker) equipped with a cryogenically cooled quadrature surface coil (CryoProbe, Bruker), under light anesthesia with a dexmedetomidine–isoflurane regimen adapted from^34^. Anesthesia was induced with 3% isoflurane for 5 min, followed by an intraperitoneal injection of dexmedetomidine (0.15 mg/kg in 0.9% NaCl). Isoflurane was then reduced to 1%, and mice were placed in the scanner 5 min after dexmedetomidine administration. During acquisition, anesthesia was maintained with dexmedetomidine (0.07 mg/kg, subcutaneous infusion at 100 µL/h) and 0.3–0.6% isoflurane in oxygen, adjusted according to respiration rate. Respiration was monitored and maintained between 80 and 110 breaths/min using a 1025-IBP-50 Small Animal Monitoring Gating System (SA Instruments), and body temperature was maintained at 37 °C using warm airflow. Functional images were acquired using a Spin-Echo Echo-Planar Imaging sequence with a surface gradient coil. Acquisition parameters were: field of view, 1.79×1.12 cm; matrix size, 128×80; 15 coronal slices; spatial resolution, 139.5×140×700 µm^3^; TR, 1.5 s; flip angle, 90°; and TE, 0.21 ms. Each session consisted of 1,600 volumes acquired over 40 min. A 10-min baseline period was acquired before CNO administration (3 mg/kg, i.p.), followed by a 30-min post-CNO acquisition period.

#### fMRI preprocessing and connectivity analysis

Functional images were preprocessed using a pipeline adapted from ^34^. Bias-field correction was performed using Advanced Normalization Tools (ANTs, v2.3.4), motion correction using AFNI, and spike removal using the SPM ArtRepair toolbox. Functional images were normalized with ANTs to the Allen Mouse Brain Connectivity template (2011; 150-µm isotropic resolution), smoothed with a 0.3-mm FWHM Gaussian kernel, and band-pass filtered between 0.01 and 0.3 Hz using Nilearn in Python. Datasets were visually inspected and excluded because of excessive deformation during normalization or motion-related artifacts. Brain parcellation was based on the Allen Mouse Brain Atlas. Mean BOLD time series were extracted for each ROI and each mouse. The analysis focused on 25 ROIs relevant to the MHb–IPN circuit: Anterior cingulate area (ACA), Infralimbic area/Prelimbic area (ILA/PL), Agranular insular area (AI), Retrosplenial area (RSP), Ammon’s horn (CA), Dentate gyrus (DG), Subiculum (SUB), Basolateral amygdalar nucleus/Basomedial amygdalar nucleus (BLA/BMA), Caudoputamen (CP), Nucleus accumbens (ACB), Central amygdalar nucleus/Medial amygdalar nucleus (CEA/MEA), Globus pallidus external segment/Globus pallidus internal segment (GPe/GPi), Epithalamus (EPI), Hypothalamus (HY), Hypothalamic lateral zone (LZ), Lateral hypothalamic area (LHA), Midbrain reticular nucleus (MRN), Ventral tegmental area (VTA), Periaqueductal gray (PAG), Dorsal nucleus raphe (DR), Parabrachial nucleus (PB), Pons, Pontine reticular nucleus (PRN), and Interpeduncular nucleus (IPN), and Dorsal peduncular area (DP).

Pairwise functional connectivity was calculated using Pearson correlation coefficients between mean BOLD time series from each ROI pair. Correlation coefficients were Fisher-transformed before group-level analysis. Dynamic functional connectivity was evaluated across the full acquisition using overlapping tapered sliding windows of 3 minutes, advanced in steps of 20 TR (30s). Windows spanning the injection procedure was excluded because of potential injection-related signal artifacts. For each window, Pearson correlations were Fisher z-transformed, and mean |z| and signed strength (defined as the sum of the correlation weights of all connections incident on a ROI,) were computed per ROI. Baseline (1–9 min) and a high-effect window (25–39 min, defined from the behavioral effect) were also analyzed as single windows using the Brain Connectivity Toolbox: signed strength, betweenness, clustering, participation coefficient (Louvain, γ = 1.07, averaged over 10 runs) and core/periphery (20 runs) to identify edges with altered network-level importance. Gq and CTL groups were compared by ANCOVA with the mouse’s own baseline as covariate. P values were obtained by permutation (5000 permutations; 20000 for time-resolved tests). Effect sizes are baseline-adjusted with bootstrap 95% CI (500 resamples). Heatmaps show Δ relative to baseline in baseline standard deviation (SD), thresholded at 3.7*SD (95th percentile of CTL). Specificity was assessed by ranking all 300 edges by adjusted d.

#### Elevated plus maze (EPM)

Anxiety-like behavior was assessed on the elevated plus maze, consisting of apparatus dimensions: arm length: 37 cm; arm width: 6 cm; height of the closed arms: 15 cm; elevation above the floor: 50 cm. Each open arm was subdivided into a proximal and distal zone for the proximal/distal analysis. CNO (3 mg/kg, i.p.) was administered 30 min before testing, and mice were allowed to explore freely for 8 min. Behavior was recorded and tracked using video-tracking software (ViewPoint), and time spent in the open arms (total, proximal, and distal) was quantified.

### Intersectional chemogenetic activation of MHb→IPN neurons

#### Viral injections and stereotaxic surgery

*Gpr151-Cre* mice (males, 2 months old at start of experiment) were anesthetized with isoflurane (4% induction, 1.5-2% maintenance) and received bilateral injection of AAV8-DIO-hM3-mCherry (pAAV-hSyn-DIO-hM3D(Gq)-mCherry, Addgene #44361-AAV8) or AAV8-DIO-mCherry (control) into the MHb. Injection coordinates in mm from bregma: MHb, AP -1.65, ML +0.45, DV -2.82; IPN, AP -3.5, ML -/+1.7, DV -4.85, angle 20°. Virus was infused in a total volume of 500 nl per site. Mice recovered for minimum 4 weeks before further procedures.

#### Behavioral testing during oxycodone dependence and naloxone-precipitated withdrawal

Mice were group-housed on a reverse light/dark cycle and received an escalating-dose oxycodone regimen (5–30 mg/kg, i.p. twice daily, days 1–11), with CNO (3 mg/kg, i.p.) administered only on test days throughout the regimen. Over the course of the oxycodone regimen and a following withdrawal phase, mice were tested in a behavioral battery consisting of open field (time in center, thigmotaxis), hot plate (thermosensitivity reflex latency), social interaction and light-dark box. Behavioral tests were conducted for the first time in the following order: hot plate (oxy d1), social interaction (oxy d2), open-field (oxy d8). The tests were conducted a second time under oxycodone deprivation (‘withdrawal’) in the following order: dark-light box (oxy deprivation d1), hot plate (oxy deprivation d2), social interaction (oxy deprivation d3), open-field (oxy deprivation d9). All tests begin 10-15 min after CNO injection. Two groups were compared: mCherry-treated mice receiving oxycodone (n=6) and hM3Dq-treated mice receiving oxycodone (n=6).

##### Open field test

Locomotor activity and anxiety-like behavior were assessed in an open field apparatus (40 cm by 40 cm; Omnitech Electronics Inc.), during the dark phase of the reverse light/dark cycle. Mice were placed in the center of the arena and allowed to explore freely for 10 min. Time spent in the center zone and thigmotaxis were automatically recorded using Fusion Software.

##### Hot plate test

Thermal nociception was assessed using a hot plate apparatus maintained at 42°C. Mice were placed on the plate for a single trial, and the latency to a nocifensive response (latency to remove/lick/shake paw) was recorded live by the experimenter, with a cutoff latency of 45 s to prevent tissue damage.

##### Social interaction test

Sociability was assessed by placing the test mouse in an individual standard housing cage and allowing free exploration alone for 5 min, after which a novel, strain-, age-, and sex-matched conspecific was introduced for 10 min. Interacting mice were tail-marked with an indelible marker the day before testing to allow identification on video. Time spent in active social interaction with the conspecific (defined as sniffing behavior) was scored manually from video recordings by an observer blinded to condition (videos were labeled with identification numbers only, without access to the group-assignment key during scoring).

##### Dark-light box test

Anxiety-like behavior was assessed using a two-compartment dark-light box apparatus (Omnitech Electronics Inc.) consisting of a brightly lit, open compartment and an enclosed dark compartment connected by a small opening. Mice were placed in the light compartment and allowed to freely explore both compartments for 10 min. Time spent in the light compartment and the number of transitions between compartments were automatically recorded using Fusion Software.

##### Oxycodone self-administration

Mice were single-housed and surgically implanted with a chronic indwelling jugular catheter (custom-made in-house with silastic tubing, 6 cm total length, fitted to a cannula bent at a curved right angle and encased in dental acrylic, as described in ^61^) for intravenous drug delivery, following a recovery period of at least 2 days before self-administration testing. Catheters were flushed daily with physiological sterile saline solution (0.9% w/v) containing heparin (60 USP units/mL). Mice were first trained to respond for food reinforcement, then randomly assigned to receive mCherry or hM3Dq virus and trained to respond on an active lever for intravenous oxycodone infusions under a fixed ratio of 1 (FR1) schedule of reinforcement; an inactive lever was concurrently available with no scheduled consequence. Completion of the response criterion on the active lever activated a cue light and delivered an infusion, followed by a 20-s time-out period. Sessions lasted 60 min and were conducted 7 days/week. Two groups were tested: mCherry-treated mice receiving oxycodone (mCherry-Oxy, n=8), and hM3Dq-treated mice receiving oxycodone (hM3-Oxy, n=7). Oxycodone or saline was delivered across ascending unit doses (0.1, 0.25, 0.6 mg/kg/infusion, tested in this fixed ascending order), with mice required to reach a criterion of stable responding (<20% variability in infusions earned across 3 consecutive sessions) before advancing to the next dose; 5–6 sessions were conducted per dose. CNO (3 mg/kg, i.p.) was administered to all groups 5 min before each session. Following the dose-response assessment, responding for oxycodone-associated cues in the absence of drug delivery (“craving” test, during which both the active and inactive levers were rendered inactive with no infusions or cue light delivered; no extinction training was required beforehand) was assessed under the same CNO pretreatment. To confirm that CNO treatment did not nonspecifically suppress operant responding, a food-motivated operant task was conducted concurrently in a different cohort (hM3Dq-Food n=8; mCherry-Food n=7), in which mice responded for food pellets under CNO (3 mg/kg, i.p.) using automated operant chambers (Med Associates, 10×10×10 cm chamber in sound-attenuating box). Injection site accuracy was confirmed post hoc by histological verification of mCherry/hM3-mCherry expression in the MHb and eGFP expression in the IPN; mice with misplaced injections were excluded from analyses (initial group sizes before exclusion: mCherry-Oxy n=9, 1 excluded; hM3-Oxy n=12, 5 excluded; hM3-saline n=4, 0 excluded; hM3Dq-Food n=12, 4 excluded; mCherry-Food n=8, 1 excluded).

### Single-Nucleus RNA Sequencing

#### Tissue collection and nuclei isolation

Habenula tissue was collected from 20 male C57BL/6J mice (∼5 months of age) and processed for single-nucleus RNA sequencing (snRNA-seq). For each biological replicate, habenular tissue from four mice was pooled prior to processing, yielding five pooled samples (two oxycodone, three food control). Pooling was performed to ensure sufficient nuclei yield from the small volume of habenular tissue obtained per animal using anatomically targeted punch biopsies. For clarity, each pooled preparation is referred to as a sample hereafter. Brains were rapidly dissected, habenular tissue was collected using 2 mm Integra™ Miltex™ Standard Biopsy Punches (Fisher Scientific), and tissue was flash-frozen prior to nuclei isolation. Nuclei were isolated from frozen tissue following the 10x Genomics Chromium single-nucleus RNA-seq protocol. Briefly, tissue was homogenized on ice to release nuclei, which were subsequently purified for downstream processing.

#### Library preparation and sequencing

Isolated nuclei were processed using the 10x Genomics Chromium platform for droplet-based barcoding and library preparation according to the manufacturer’s instructions. Sequencing libraries were generated using the Chromium Single Cell 3’ Gene Expression kit and sequenced on an Illumina platform.

#### Ambient RNA correction

Ambient RNA contamination was corrected using CellBender (remove-background; v0.3.2). For each sample, the expected number of cells was set to 10,000, consistent with the target cell recovery of the 10x Genomics Chromium platform, and 15,000 droplets were included to extend beyond the knee point of the barcode rank distribution. A false positive rate of 0.01 and 150 training epochs was used. Corrected count matrices were used for all downstream analyses, and identical parameters were applied across all samples.

#### Quality control and filtering

Following ambient RNA correction, nuclei were filtered based on standard quality control metrics. Barcodes with fewer than 300 or more than 6,000 detected genes, fewer than 350 or more than 15,000 total counts, or mitochondrial transcript fractions exceeding 5% were excluded. The 5% mitochondrial threshold is consistent with established guidelines for single-nucleus RNA sequencing, in which low mitochondrial content is expected due to the nuclear isolation procedure; a threshold of 5% accommodates nuclear-encoded mitochondrial transcripts while excluding genuine high-mitochondrial outliers inconsistent with intact nuclei. Genes detected in fewer than three nuclei were removed. Thresholds were determined by inspection of quality control distributions and applied consistently across all samples.

#### Doublet detection

Doublet detection was performed using Scrublet (v0.2.3) applied independently to each sample on CellBender-corrected count matrices. Predicted doublets were excluded prior to downstream analysis, yielding 54,062 nuclei retained.

#### Data processing, integration, and clustering

Gene expression matrices were normalized to 10,000 counts per nucleus and log-transformed prior to analysis. Highly variable genes were identified using batch-aware selection (min_mean=0.1, max_mean=1.5, min_disp=0.2), yielding 3,337 genes used for dimensionality reduction. Gene expression values were then scaled to unit variance and clipped at a maximum value of 10 prior to dimensionality reduction. Principal component analysis (PCA) was performed using 30 components, with the first 15 principal components retained for downstream analysis based on visual inspection of the variance ratio plot. Batch effects across samples were corrected using Harmony. A neighborhood graph was constructed using 30 nearest neighbors, and two-dimensional embeddings were generated using UMAP (minimum distance = 0.1). Unsupervised clustering was performed using the Leiden algorithm at a resolution of 0.4 (iterations = -1), yielding 16 clusters.

### Cell type annotation

Cell type identity was assigned to each of the 16 unsupervised Leiden clusters based on the expression of canonical marker genes, inspected using dot plots of mean expression and fraction of expressing nuclei per cluster. Cluster identities were determined by enrichment of established marker genes for known habenular and non-neuronal cell types: lateral habenula (LHb) neurons were identified by expression of Htr2c, Pcdh10, Gabra1, and Gap43; GABAergic/LHb neurons by Gad1, Gad2, and Slc32a1; medial habenula (MHb) neurons by *Tac2, Chrna3,* and *Gpr151*, with two Leiden clusters assigned to this population and subsequently merged into a single MHb annotation; oligodendrocytes (ODCs) by Mbp, Mog, and Mag; astrocytes (ASTs) by Slc1a2 and Aqp4; oligodendrocyte precursor cells (OPCs) by Pdgfra; microglia by Tmem119 and Csf1r; ependymal cells by Foxj1; and endothelial cells by Pecam1, Cdh5, and Rsph1. Clusters exhibiting elevated mitochondrial transcript fractions or high predicted doublet scores, without clear marker gene identity, were flagged accordingly and retained in the dataset. Prior to MHb subclustering, we confirmed that excluded populations (non-habenular clusters, high mitochondrial content, and high doublet score clusters) showed negligible expression of canonical MHb marker genes (*Tac2, Gpr151, Chrna3, Chat, Slc18a3*; <0.5% expressing nuclei in non-habenular clusters), indicating that MHb nuclei were not appreciably lost during cell type assignment.

#### MHb subcluster analysis

To characterize transcriptional diversity within the medial habenula, nuclei assigned to the MHb cell type category were isolated and subjected to independent reclustering. Highly variable genes were reidentified on the MHb subset (min_mean=0.1, max_mean=1.3, min_disp=0.2), yielding 2,742 genes for dimensionality reduction. Data were rescaled and PCA was performed, with the first 11 principal components retained based on variance ratio inspection. Batch effects were corrected using Harmony, a neighborhood graph was constructed using 30 nearest neighbors, and UMAP embeddings were generated. Leiden clustering at a resolution of 0.4 yielded 9 distinct MHb subpopulations, which were annotated based on canonical marker gene expression and quality control metrics.

#### MHb subcluster annotation

MHb subcluster identities were assigned based on canonical marker gene expression, guided by the anatomical and transcriptional framework established by ^39^, which defines regionally distinct MHb subpopulations in the mouse. Cluster annotations were informed by established regional markers and inspected using dot plots of mean expression and fraction of expressing nuclei per subcluster. Six transcriptionally distinct MHb subpopulations were identified: ventromedial (MHbVm), ventrolateral (MHbVl), dorsal (MHbD), superior (MHbS), HbX, and MHb/LHb-other. MHbVm neurons were defined by expression of Tac2, Fgf1, Satb1, and Slc18a3; MHbVl neurons by Syt15, Spon1, and Sema3d; MHbD neurons by Calb1, Rprm, Col16a1, Adcyap1, Wif1, and Cck; MHbS neurons by Fxyd7, Avil, Asic4, and Pygm; HbX (habenula border zone) neurons by Cartpt expression with absence of Tac2, Tac1, and Chat; and MHb/LHb-other neurons by Slc17a6 with co-expression of Rasd2 and Fxyd6. Subclusters exhibiting elevated mitochondrial transcript fractions (Highest MT%) or poor transcriptomic quality (Low Quality) were flagged accordingly and retained in the dataset, as well as a Glial population.

#### Differential gene expression analysis

Differential gene expression (DGE) analysis was performed using the t-test method implemented in Scanpy (sc.tl.rank_genes_groups), applied independently to each Leiden cluster. Within each cluster, oxycodone and food control conditions were compared pairwise, with each direction tested separately to identify genes upregulated in each condition. Analysis was performed on both the normalized and log-transformed data (accessed via .raw) and the highly variable gene (HVG) subset. Adjusted p-values were computed and exported for all genes. This analysis was performed on both the full habenula dataset and the isolated MHb subset. Genes with an adjusted p-value < 0.01 were considered statistically significant.

### Visium HD Spatial Transcriptomics

#### Tissue collection

Whole brains were collected from three male C57BL/6J mice (∼5 months of age) for Visium HD spatial transcriptomic analysis. Brains were rapidly dissected and flash frozen to preserve RNA integrity for downstream sectioning.

#### Visium HD workflow

Frozen brain tissue was cryo-sectioned at 10 µm thickness and processed using the 10x Genomics Visium HD spatial transcriptomics workflow according to the manufacturer’s protocol. Tissue sections were mounted onto Visium HD slides, fixed, stained, and imaged prior to RNA capture and library preparation.

#### Spatial transcriptomics and preprocessing

Three samples were processed for Visium HD analysis; however, one sample was excluded prior to downstream analysis as inspection revealed the sectioning plane did not correspond to the anatomical level of the other two samples. Raw sequencing data were processed using Space Ranger (v3.0.0, 10x Genomics) to generate feature-barcode matrices and spatial coordinates. Visium HD spatial transcriptomic data were then processed using Squidpy (v1.6.5). Visium HD generates data at a native resolution of 2 µm square bins; for this study, data were analyzed at 8 µm bin resolution, which aggregates 4×4 bins to approximate single-cell scale and provides sufficient transcript counts per bin for robust downstream analysis. Spatial transcriptomic bins with mitochondrial transcript fractions exceeding 20% were excluded from downstream analysis; this threshold was determined by visual inspection of the mitochondrial transcript distribution and applied consistently across samples. The higher mitochondrial threshold relative to snRNA-seq reflects the fact that Visium HD captures cytoplasmic RNA, in which mitochondrial transcripts are naturally more abundant. No minimum count or gene filter was applied at the bin level, as bins represent spatial capture areas rather than individual cells and transcript counts vary naturally with local tissue content. Following QC filtering, 30,031 8 µm bins were retained within the habenula region of interest across the two samples included in downstream analysis. Spatial coordinates and associated metadata were retained for downstream spatial modeling.

#### Cell2location modeling

Cell2location is a Bayesian model that deconvolves spatial transcriptomic data to infer the abundance of cell types at each spatial location, using a reference single-cell dataset to learn cell-type–specific gene expression signatures. Cell-type abundance was estimated using cell2location (version 0.1.5), leveraging a reference dataset of annotated habenular cell populations derived from our own single-nucleus RNA sequencing data. To match the condition of the Visium HD tissue sections, only nuclei from food control animals were included in the reference; oxycodone-exposed nuclei were excluded. The reference comprised 28,656 control nuclei spanning 18 annotated cell types, filtered to the 17,695 genes shared with the Visium HD panel. Cell-type–specific gene expression signatures were first derived from the reference using a negative binomial regression model (max_epochs = 250; convergence confirmed by ELBO stabilization), with batch identity included as a covariate. CellBender-corrected count matrices from the snRNA-seq reference dataset, along with raw Visium HD bin count matrices, were provided as input to the spatial model, as required by cell2location. The spatial model was trained with a prior of two cells per location (N_cells_per_location = 2, reflecting the expected median of 1–2 cells per 8 µm Visium HD bin) and a detection alpha of 20. Training was run for 2,000 epochs (batch_size = 8,192; convergence confirmed by ELBO stabilization). Posterior distributions of cell-type abundance were extracted using the export_posterior function; the 5% quantile (q05_cell_abundance_w_sf) was used to obtain conservative abundance estimates, reducing false-positive cell-type assignments.

#### Spatial visualization

Spatial maps were generated using Squidpy’s spatial plotting functions. Continuous abundance maps — which display the predicted abundance of each cell type per spatial bin as a color gradient — were generated for the six MHb subpopulations: MHbVm, MHbVl, MHbD, MHbS, HbX, and MHb/LHb-other. Each cell type was visualized using a custom color palette matched to the snRNA-seq UMAP color scheme to ensure consistency across figures. Color scale parameters were maintained independently for each abundance map to preserve the full dynamic range of each cell type’s predicted distribution.

### RNAscope in situ hybridization

The brain of one wild-type female mouse (2.8 months old) was post-fixed in freshly prepared 4% paraformaldehyde (PFA) in 1× PBS for 24 h at 4°C, cryoprotected in 30% sucrose in 1× PBS for 72 h at 4°C, embedded in Optimal Cutting Temperature (OCT) compound, frozen on dry ice and stored at −80°C. Coronal sections (14 µm) containing the habenula (5 sections) or the interpeduncular nucleus (3 sections) were cut on a cryostat, mounted on Superfrost Plus slides and stored at −80°C. Transcripts were detected using the RNAscope Multiplex Fluorescent Reagent Kit v2 (ACD, Cat#323110) according to the manufacturer’s protocol for fixed-frozen tissue, with the following modifications: slides were washed in 1× PBS to remove OCT, baked for 15 min at 60°C, post-fixed in 4% PFA for 15 min at 4°C and dehydrated in an ethanol series; target retrieval was performed for 15 min at ≥99°C in a steamer; and sections were digested with Protease III for 25 min at 40°C. Sections were hybridized for 2 h at 40°C with probes against Gpr151 (Mm-Gpr151, ACD Cat# 317321, channel C2) and Oprm1 (Mm-Oprm1, ACD Cat#315841, channel C1), and signals were developed with TSA Vivid fluorophores 570 for C1 (ACD, Cat#323273) and 650 for C2 (ACD, Cat#323272), 1:1000. Nuclei were counterstained and sections mounted with ProLong Diamond Antifade Mountant with DAPI (Thermo Fisher Scientific). Sections were imaged on a Zeiss LSM700 confocal microscope with 20× and 40× objectives. Co-expression of Gpr151 and Oprm1 transcripts within individual somata was assessed in the ventrolateral medial habenula and HbX using QuPath.

### Translating-ribosome affinity purification sequencing (TRAP) and RNA sequencing

#### Animals and oxycodone treatment

TRAP was performed in *Gpr151-Cre*;TRAP and ChAT-bac;TRAP (ChAT-Rpl10a) mice, either *Gpr151* wild-type or *Gpr151*-KO. *Gpr151-cre* mice received one intraperitoneal injection per day for 7 consecutive days of oxycodone (5 mg/kg; 0.5 mg/ml, 0.01 ml/g body weight) or saline (0.9% NaCl), and were euthanized by cervical dislocation 30 min after the last injection. For the *Gpr151-Cre*;TRAP experiment, 24 mice of both sexes (11–14 weeks of age at the start of the experiment) were used. Each immunoprecipitation (IP) used habenular tissue pooled from three mice of the same genotype and treatment, yielding two biological replicates for each of the four groups (wild-type saline, wild-type oxycodone, *Gpr151*-KO saline, *Gpr151*-KO oxycodone; eight IPs in total). For the ChAT-bac;TRAP experiment, 27 mice of both sexes (11–14 weeks of age at the start of the experiment) were used. Each immunoprecipitation (IP) used habenular tissue pooled from three mice of the same genotype and treatment, of mixed sex (two males and one female, or two females and one male) yielding 4 biological replicates for ChAT-bac;TRAP group and 5 biological replicated for ChAT-bac;TRAP;*GPR151*-KO group; nine IPs in total).

#### TRAP procedure

TRAP was performed as described^68^ with minor modifications. Habenulae were dissected on ice in dissection buffer containing 100 µg/ml cycloheximide and homogenized in 2 ml homogenization buffer (10 mM HEPES-KOH pH 7.4, 150 mM KCl, 5 mM MgCl2, 0.5 mM DTT, protease and RNase inhibitors, 100 µg/ml cycloheximide) using a Teflon-glass homogenizer (12 strokes). Homogenates were centrifuged at 2,000 × g for 10 min at 4°C, the supernatant was adjusted to 1% NP-40 and 30 mM DHPC, and lysates were cleared at 20,000 × g for 15 min at 4°C. An aliquot of the cleared lysate was kept as input. The remaining lysate was incubated overnight (16–20 h) at 4°C with 300 µl Dynabeads MyOne Streptavidin T1 per sample, coated with biotinylated Protein L and 50 µg each of the anti-GFP antibodies 19C8 and 19F7. Beads were washed four times in a high-salt buffer (0.35 M KCl, 1% NP-40) and bound RNA was eluted in RLT buffer (Qiagen) containing β-mercaptoethanol. RNA from IP and input samples was purified using RNeasy MinElute columns (Qiagen) with on-column DNase I digestion, and its concentration and integrity were assessed on an Agilent 4200 TapeStation (RIN: 8-10).

#### Library preparation, sequencing, and data analysis

Libraries were prepared using the Revelo RNA-Seq High Sensitivity Core Module (Tecan, Cat# 30201358) from RNA and sequenced by the Genomics Resource Center (RRID:SCR_020986) at The Rockefeller University on an Illumina NovaSeq 6000 (SP flow cell, 2 × 150 bp paired-end reads). Reads were processed and assigned to Ensembl-annotated genes on the mouse GRCm38/mm10 assembly. Ensembl gene identifiers were mapped to symbols with org.Mm.eg.db 3.19.1 and AnnotationDbi 1.66.0. All downstream analysis was performed with DESeq2 1.44.0 in R 4.4.0. For the comparison of the two TRAP lines and fractions (Figures 4J and 4K), eighteen wild-type libraries were analysed together: eight from the *Gpr151-Cre* cohort (four immunoprecipitates, four inputs) and ten from the ChAT-bac;TRAP cohort (eight immunoprecipitates, two inputs). All eighteen were normalized in a single DESeq2 size-factor estimation step, placing every sample on a common sequencing-depth scale and keeping immunoprecipitates and inputs directly comparable. Counts were then variance-stabilized (VST), which places values on an approximately log2 scale while damping the variance of low-count genes. Marker genes were taken from the single-nucleus RNA-seq compartment markers shown in Figure 4E and are displayed in the same order. Samples were grouped by TRAP line and fraction, pooling saline- and oxycodone-treated animals within each group, giving four groups: ChAT-bac;TRAP immunoprecipitate, ChAT-bac;TRAP input, *Gpr151-Cre* immunoprecipitate and *Gpr151-Cre* input. For each gene, the mean VST value was computed within each group and these group means were z-scored across the four groups, so that colour reflects the relative position of a group among groups for that gene rather than absolute expression. Differential expression was analysed within the *Gpr151-Cre* cohort using the DESeq2 Wald test, with p values adjusted by the Benjamini-Hochberg procedure. The effect of genotype was tested among immunoprecipitates only, comparing *Gpr151-Cre*;TRAP;*Gpr151*-KO with *Gpr151-Cre;*TRAP across 13,679 genes. The effect of oxycodone was tested separately within each genotype, with the change in the immunoprecipitate evaluated relative to the change in the matched input, across 13,334 genes. With two pooled replicates per group, these analyses are powered to detect only large effects. Read coverage at the Gpr151, Oprm1 and Chat loci (Figures 4K and 5H) was visualized using the Integrative Genomics Viewer (IGV) version 2.19.1. Heatmaps were drawn with ComplexHeatmap 2.20.0 and circlize 0.4.16. Volcano plots (Figure 5F) were drawn with ggplot2 4.0.0 and ggrepel 0.9.5, with the two genotypes on shared axes. Figures 5E and 5G show log2 fold changes with their 95% confidence intervals for the genes indicated.

### GPR151 and MOR immunofluorescence

The brain of one adult wild-type male mouse (2 months old) was post-fixed in freshly prepared 4% paraformaldehyde (PFA) in 1× PBS for 24 h at 4°C, cryoprotected in 30% sucrose in 1× PBS for 72 h at 4°C, embedded in Optimal Cutting Temperature (OCT) compound, frozen on dry ice and stored at −80°C. Coronal sections (14 µm) were cut on a cryostat and mounted on Superfrost Plus slides. Two sections containing the habenula and two sections containing the interpeduncular nucleus (IPN) were analyzed. Slides stored at −80°C were thawed at room temperature (RT) for 10–20 min and rehydrated for 10 min in PBST (0.01 M PBS containing 0.3% Triton X-100). A hydrophobic barrier was drawn around the sections, and non-specific binding was blocked for 30 min at RT in TSA blocking buffer (0.5% w/v TSA blocking reagent dissolved in PBST at 50°C, cooled to RT and stored at 4°C). Sections were incubated overnight at 4°C with a goat polyclonal anti-GPR151 antibody (1:500; Santa Cruz, RRID:AB_2113821) and a rabbit polyclonal anti-mu opioid receptor antibody (1:1000; Immunostar, RRID:AB_10730727), diluted in blocking buffer. After three 15-min washes in PBST, sections were incubated for 2 h at RT with donkey anti-goat IgG (H+L) cross-adsorbed secondary antibody, Alexa Fluor 488 (Invitrogen, Cat# A-11055), and donkey anti-rabbit IgG (H+L) highly cross-adsorbed secondary antibody, Alexa Fluor 594 (Invitrogen, Cat# A-21207), each at 1:500 in blocking buffer, washed three times for 15 min in PBST, and coverslipped with VECTASHIELD mounting medium (Vector Laboratories). Sections were imaged on a Zeiss LSM700 confocal microscope in the medial habenula and IPN, and acquisitions were analyzed using Qupath.

### Bimolecular Fluorescence Complementation (BiFC)

#### Expression vectors and fusion proteins

For bimolecular fluorescence complementation (BiFC) experiments, sequences encoding amino acid residues 1-155 and 156-238 of the Venus variant of YFP were subcloned in pcDNA3.1 vector to obtain complementary Venus hemi-truncated proteins. Then human cDNA for MOR and GPR151 were subcloned into pcDNA3.1-nYFP and pcDNA3.1-cYFP to provide a plasmid that expresses the receptor fused to the hemitruncated nVenus-YFP or cVenus-YFP on the C-terminal end of the receptor (MOR-nYFP and MOR-cYFP, GPR151-nYFP and GPR151R-cYFP). The expression of constructs was evaluated by confocal microscopy and the receptor-fusion protein functionality by ERK1/2 phosphorylation.

#### Cell culture and transfection

HEK-293T cells were grown in Dulbecco’s modified Eagle’s medium (DMEM; Gibco, Paisley, Scotland) supplemented with 2 mM L-glutamine, 100 U/ml penicillin/streptomycin, 100 µg/ml sodium pyruvate, minimum essential medium nonessential amino acids solution (1/100), and 5% (v/v) heat-inactivated fetal bovine serum (FBS; Invitrogen, Carlsbad, CA) and cells were maintained at 37 °C in an atmosphere of 5% CO2. HEK-239T cells growing in 6-well dishes were transiently transfected using the PEI method, as described previoulsy^69^. HEK-293T cells grown in six-well plates were transiently transfected using the PEI method, as described previously^69^. The amount of transfected cDNA was 4 μg for each construct, except in the experiments where non-fused receptors were additionally transfected: 4 μM, 4 μM and 16 μM in the experiments with MOR-cYFP, MOR-nYFP and GPR151, respectively; and 4 μM, 4 μM and 1 μM in the experiments with GPR151-cYFP, GPR151-nYFP and MOR, respectively. Sample protein concentration was determined using a Bradford assay kit (Bio-Rad, Munich, Germany) and bovine serum albumin dilutions as standards.

#### TAT-conjugated TM peptides

To facilitate the cell-penetrating integration of transmembrane (TM) domains into the plasma membrane, peptides corresponding to the seven individual TM domains of human MOR or human GPR151 were synthesized and fused to a cell-penetrating peptide derived from the basic domain of the HIV-1 transactivator of transcription (TAT; sequence: YGRKKRRQRRR). All TM peptides were synthesized by Genemed Synthesis Inc. (San Antonio, TX, USA) and custom-prepared at the UPF and CSIC core facilities (Barcelona, Spain). Because the cationic TAT peptide specifically binds to phosphatidylinositol 4,5-bisphosphate [PI (4,5) P ] localized on the inner leaflet of the plasma membrane, the TAT motif was strategically positioned based on the topological orientation of each TM helix. Specifically, TAT was fused to the N-terminus of TM2, TM4, and TM6 peptides, and to the C-terminus of TM1, TM3, TM5, and TM7 peptides. This design ensures that each exogenously introduced TM domain inserts into the lipid bilayer with the correct native orientation.

#### Peptide Sequences

The complete amino acid sequences of the TAT-conjugated TM constructs are listed below:

- MOR-TM1: TAITIMALYSIVCVVGLFGNFLVMYYGRKKRRQRRR
- MOR-TM2: YGRKKRRQRRRIYIFNLALADALATSTLPFQSVNYL
- MOR-TM3: KIVISIDYYNMFTSIFTLCTMSVYGRKKRRQRRR
- MOR-TM4: YGRKKRRQRRRAKIINVCNWILSSAIGLPVMFM
- MOR-TM5: ENLLKICVFIFAFIMPVLIITVCYGYGRKKRRQRRR
- MOR-TM6: YGRKKRRQRRRITRMVLVVVAVFIVCWTPIHIYVIIKA
- MOR-TM7: FQTVSWHFCIALGYTNSCLNPVLYYGRKKRRQRRR
- GPR151-TM1: LLVAVCLVGFVGNLCVIGILLYGRKKRRQRRR
- GPR151-TM2: YGRKKRRQRRRMIHSLILNLSLADLSLLLFSA
- GPR151-TM3: FIHTCMAAKSLTIVVVAKVCFYGRKKRRQRRR
- GPR151-TM4: YGRKKRRQRRRIWSVLVAIWTVASLLPLPEWF
- GPR151-TM5: FGKLYPLLAFGLPLFFASFYFYGRKKRRQRRR
- GPR151-TM6: YGRKKRRQRRRLSIAIISALLWLPEWVAWLWV
- GPR151-TM7: FIALSQVLMFSISSANPLIFLYGRKKRRQRRR

#### Assay

HEK-293T cells were treated or not with the indicated TAT-TM peptides (4 μM) for 4 h at 37°C 48 h after transient co-transfection with the cDNA encoding the receptor fused to n-YFP and the receptor fused to c-YFP. Reconstituted YFP expression was quantified by distributing the cells (20 μg protein) in 96-well microplates (black plates with a transparent bottom, Porvair, King’s Lynn), and emission fluorescence at 530 nm was read in a Fluo Star Optima Fluorimeter (BMG Labtechnologies) equipped with a high-energy xenon flash lamp, using a 10 nm bandwidth excitation filter at 400 nm reading. Protein fluorescence expression was determined as fluorescence of the sample minus the fluorescence of cells not expressing the fusion proteins (basal). Control cells expressing MOR-nYFP and cYFP or GPR151-cYFP and nYFP showed similar fluorescence levels to non-transfected cells. The amount of transfected cDNA was 4 μg for each construct, except in the experiments where non-fused receptors were additionally transfected: 4 μM, 4 μM and 16 μM in the experiments with MOR-cYFP, MOR-nYFP and GPR151, respectively; and 4 μM, 4 μM and 1 μM in the experiments with GPR151-cYFP, GPR151-nYFP and MOR, respectively.

### In situ proximity ligation assay (PLA)

Mice were sacrificed by cervical dislocation, and their brains were rapidly harvested and immersed in ice-cold, oxygenated (95% O_2_ / 5% CO_2_) Krebs-HCO3^-^ buffer (in mM: 124 NaCl, 4 KCl, 1.25 KH_2_PO_4_, 1.5 MgCl_2_, 1.5 CaCl_2_, 10 glucose, and 26 NaHCO_3_, pH 7.4). Coronal slices (500 μm thick) were cut at 4°C in the same buffer, gradually warmed to 30°C, and incubated under constant oxygenation (95% O_2_ / 5% CO_2_) for 4–5 h in an Eppendorf Thermomixer (5 Prime, Boulder, CO, USA) with or without TM peptides (4 μM). Following incubation, slices were fixed in 4% paraformaldehyde (1 h at 4°C), washed in Tris-buffered saline (50 mM Tris-HCl, 0.9% NaCl, pH 7.8), cryoprotected in 30% sucrose (24 h at 4°C), and stored at - 20°C. Coronal sections (20 μm thick) were subsequently cut on a freezing cryostat (Leica Jung CM-3000), mounted on glass slides, and frozen at -20°C until further use. Receptor complexes were detected using the Duolink in situ PLA Detection Kit (Sigma-Aldrich) according to the manufacturer’s protocol. Sections were thawed, washed in PBS, and permeabilized with 0.01% Triton X-100 in PBS for 10 min. MOR–GPR151 complexes were labeled using a mixture of mouse anti-MOR monoclonal antibody (1:200; Cat# 677014, Invitrogen) and rabbit anti-GPR151 antibody (1:200; Cat# SAB4500418, Sigma). Secondary detection was performed using anti-mouse MINUS (1:5) and anti-rabbit PLUS (1:5) PLA probes. Slides were mounted with DAPI-containing mounting medium and imaged on a Zeiss LSM880 confocal microscope using a 63X oil-immersion objective (N.A. 1.4). Z-stacks (9–15 optical sections at 1 μm intervals) were acquired using 405 nm and 561 nm laser lines. Images were opened and processed with Image J software (National Institutes of Health, Bethesda, MD). Quantification of cells containing one or more red dots versus total cells (blue nuclei), percentage of positive cells, and the total number of red dots found in stained cells versus total stained cells (cells containing red dots), ratio (r), were determined using the Fiji package (http://pacific.mpi-cbg.de). Nuclei and red dots were counted on the maximum projections of each image stack. After getting the projection, each channel was processed individually. The blue nuclei and red dots were segmented by filtering with a median filter, subtracting the background, enhancing the contrast with the Contrast Limited Adaptive Histogram Equalization (CLAHE) plug-in, and finally applying a threshold to obtain the binary image and the regions of interest (ROIs). A total of 1,500–3,000 cells from 15 fields (63X) for each condition were analyzed across five animals.

### Complemented donor–acceptor resonance energy transfer (CODA-RET)

#### Plasmids and Constructs

The cDNAs encoding the human μ-opioid receptor (MOR) were obtained from the cDNA Resource Center (clone ID: OPRM1). The cDNAs encoding human GPR151 were kindly provided by Dr. Paul J. Kenny’s laboratory (Icahn School of Medicine at Mount Sinai). To ensure efficient cell-surface expression and biochemical detection, GPR151 was N-terminally tagged with an mGluR5 signal peptide (KTIIALSYIFCLVFAD) followed by a Flag epitope, while MOR was N-terminally tagged with the same mGluR5 signal peptide and a Myc epitope. For the CODA-RET assays, complementary fragments of Renilla luciferase 8 (Rluc8)—designated as nRluc (amino acids 1–229) and cRLuc (amino acids 230–311)—were fused in-frame to the C-termini of MOR and GPR151, respectively, into the pcDNA3.1(+) vector using pcDNA3.1+ at XhoI (5’) and XbaI (3’) restriction sites. The primary experimental configuration utilized was MOR–nRluc and GPR151–cRLuc, with MOR–nRluc and MOR–cRLuc serving as the homodimeric control. The heterotrimeric G-protein constructs, including Gαi1-Venus (with Venus inserted into the internal loop at position 91 of Gαi1. Gαi1-Venus, untagged Gβ1and untagged Gγ2, were kindly provided by Dr. Jonathan A. Javitch’s laboratory (Columbia University). All constructs were verified by automated DNA sequencing.

#### Assay

The receptor–fragment configurations used were MOR-nRluc8 and GPR151-cRLuc8 (or MOR-cRLuc8 as a homodimeric control). The heterotrimeric G-protein complex consisted of Gαi1–Venus (with Venus inserted at position 91 of Gαi1), untagged Gβ1, and untagged Gγ2. Human embryonic kidney cells (HEK-293T) were maintained in Dulbecco’s modified Eagle’s medium (DMEM) supplemented with 10% fetal bovine serum (FBS). For transfection, a constant total amount of 19.5 μg plasmid DNA was introduced into cells in 10-cm dishes using polyethylenimine (PEI) at a DNA: PEI mass ratio of 1:2. The plasmid mixture contained the N-terminal receptor fragment, C-terminal receptor fragment, Gα–Venus, Gβ1, and Gγ2 at amounts of 1.66 μg, 3.33 μg, 5.0 μg, 4.5 μg, and 5.0 μg, respectively. Experiments were performed at approximately 48 h post-transfection. CODA-RET was employed to measure morphine-induced changes in energy transfer between the donor (the functional Rluc8 reconstituted via bimolecular complementation of the receptor-fused nRluc and cRLuc fragments) and the Gα–Venus acceptor. Cells were harvested, washed, and resuspended in phosphate-buffered saline (PBS) with 0.1 glucose and 2 mM NaHSO3. Approximately 200,000 cells per well were distributed into 96-well plates. Coelenterazine H was added to a final concentration of 5 μM, followed by the addition of varying concentrations of morphine (10-10 M to 10-4 M) to stimulate the cells before BRET measurement. For antagonist SNAP-398299, cells were first pre-incubated with vehicle control or varying concentrations of SNAP-398299 for 15 min at room temperature. SNAPs details can be found in^70^. Following the antagonist pre-incubation, the luciferase substrate coelenterazine H was added to a final concentration of 5 μM. Cells were then immediately stimulated with cumulative serial dilutions of morphine, covering a concentration range from 10-10 M to 10-4 M. To capture the peak heterotrimeric G-protein activation dynamics, the donor and acceptor emission signals were measured exactly 2 min after morphine addition using a Mithras LB940 microplate reader (Berthold Technologies, Bad Wildbad, Germany). The BRET ratio was calculated as the ratio of the light emitted by the Venus acceptor (535 nm) over the light emitted by the Rluc8 donor (480 nm). For dose-response curves, data were normalized by subtracting the basal BRET ratio obtained in the absence of morphine.

#### Data Analysis

All BRET data were analyzed using GraphPad Prism. Receptor activation curves were generated by plotting the BRET ratio against the logarithmic concentrations of morphine. The dose-response data were fitted using a non-linear regression model (log[agonist] vs. response; three parameters) to determine the maximal effect Emax and EC50 values. The Emax values for each individual experiment were calculated by subtracting the basal BRET ratio from the asymptotic maximum of the fitted curve. Statistical comparisons between the two groups (MOR-nRluc/MOR-cRLuc vs. MOR-nRluc/GPR151-cRLuc) were performed using an unpaired two-tailed Student’s test. Data are presented as mean ± S.E.M. from at least three independent experiments, and statistical significance was defined as P<0.05.

### Identification and pharmacological characterization of GPR151 modulators

#### β-Arrestin recruitment

β-Arrestin recruitment was measured by enzyme fragment complementation using PathHunter CHO-K1 cell lines expressing GPR151 (Eurofins DiscoverX, 93-0381C2A) or GALR1 (93-0228C2) or DRD2 (793-0579C2). Cells were seeded at 1,000 cells per well in 3 µL into white 1536-well plates and cultured overnight at 37 °C, 5% CO_2_. Compounds (30 nL) were added by acoustic dispensing and plates were incubated for 2 h at 37 °C. PathHunter detection reagent was added at a 1:1 ratio, plates were incubated for 1 h at room temperature, and chemiluminescence was read on a ViewLux reader (PerkinElmer).

#### Calcium mobilization

MultiScreen CHO-K1 Gα16/Gqi5 stable cell lines expressing human GPR151 (Multispan, CG1181-1) were seeded at 1,500 cells per well in 3 µL into black clear-bottom 1536-well plates and cultured overnight. Cells were loaded with Screen Quest Calbryte-520 probenecid-free, wash-free calcium dye (AAT Bioquest, 36319) for 30 min at 37 °C followed by 15 min at room temperature. Baseline fluorescence was recorded, compounds were added, and intracellular calcium was monitored in real time on a FLIPR Tetra (Molecular Devices). Peak response (maximum minus minimum) was used for quantification. Calcium mobilization was assessed in agonist mode by measuring the response following compound addition. No validated GPR151 agonist was available for an agonist-challenge inhibition assay under our experimental conditions.

#### cAMP accumulation

cAMP was measured with the HTRF cAMP Gs Dynamic kit (Cisbio, 62AM4PEB) in Gi/o mode, using a Flp-In HEK293 cell line stably expressing human GPR151. Cells were seeded at 300 cells per well in 3 µL into white 1536-well plates and cultured overnight. IBMX (0.5 mM final) and compounds were added and plates were incubated for 30 min at 37 °C, followed by forskolin (1 µM final) for a further 30 min at 37 °C. Detection antibodies were added, plates were incubated for 1 h at room temperature, and HTRF ratios (665/620 nm) were read on an EnVision reader (PerkinElmer). The cAMP assay uses competitive HTRF detection: higher cellular cAMP produces a lower HTRF signal. Ratios were normalized to vehicle- and forskolin-treated in-plate controls.

#### Receptor internalization

An N-terminal HiBiT tag was introduced on the extracellular side of human GPR151 and the construct cloned into pcDNA5/FRT. A stable line was generated in Flp-In HEK293 cells (Invitrogen) by co-transfection with pOG44 using Lipofectamine 2000 and selection in hygromycin B according to the manufacturer’s instructions. Cells were seeded at 1,500 cells per well in 3 µL into 1536-well plates and cultured overnight. Compounds (30 nL) were added and plates were incubated for 1 h at 37 °C. Cell-surface receptor was quantified by adding Nano-Glo HiBiT extracellular detection reagent (Promega) at a 1:1 ratio, with luminescence read on a ViewLux reader after 10 min at room temperature. Activity is normalized to in-plate controls.

#### Data analysis

Concentration–response curves were fitted in GraphPad Prism using a four-parameter sigmoidal model.

### Computational modeling

#### Evolutionary analysis

##### Homology search and multiple sequence alignment

To identify close human paralogs of GPR151, a BLASTp search was performed via the EMBL-EBI server using the human GPR151 canonical sequence (UniProt ID: Q8TDV0) as a query against the human UniProtKB/Swiss-Prot database, employing a BLOSUM45 substitution matrix with gap open and extension penalties of 15 and 2, respectively (neighboring words threshold: 14; window for multiple hits: 60). Canonical sequences of the top-scoring homologous receptors were retrieved from UniProt. To minimize alignment noise arising from highly variable and structurally unresolved N- and C-terminal tails, sequences were trimmed to span only the transmembrane core. Multiple sequence alignment (MSA) was conducted using MAFFT (v7) employing the high-accuracy iterative refinement strategy L-INS-i (--localpair --maxiterate 1000). Preliminary phylogenetic reconstructions revealed that the inclusion of GPR150 introduced topological instability due to long-branch attraction (LBA) artifacts; therefore, GPR150 was excluded from the final dataset, which comprised 18 receptor taxa.

##### Phylogenetic tree reconstruction and topology testing

Maximum-likelihood (ML) phylogenetic inference was performed using IQ-TREE 2. The best-fit amino acid substitution model (Q.pfam+I+G4) was automatically selected according to the Bayesian Information Criterion (BIC) using ModelFinder. Branch support was assessed using 1,000 replicates of the Ultrafast Bootstrap (UFBoot) approximation. The opioid receptor clade (MOR, DOR, KOR-1, and KOR-3) was designated as the outgroup to root the tree, providing an optimal evolutionary distance to polarize the galanin receptor family without disrupting alignment homology. To statistically evaluate the placement of GPR151 despite its long branch, tree topology tests were conducted in IQ-TREE 2 using the Approximately Unbiased (AU) test. Constrained trees forcing the placement of GPR151 into all alternative branches were generated and compared against the unconstrained ML tree; all alternative placements were significantly rejected (p-AU < 0.05), whereas the clustering of GPR151 within the galanin receptor clade received maximal statistical support (p-AU = 1.000).

##### Evolutionary conservation and sequence logos

Residue-level evolutionary conservation rates for GPR151 were calculated using the ConSurf server based on the experimental cryo-EM structure of GPR151 (PDB ID: 9W3L), and the resulting conservation scores were mapped onto the atomic coordinates using a continuous color scale. Orthologous sequence alignments and position-specific information content (in bits) for GPR151 and its closest clade relative, Gal3R, were extracted from the GPCR-Evolution database (GPCRevolutionDB) to generate comparative sequence logos for orthosteric binding-cavity residues across TM2, TM3, TM6, and TM7 (numbered according to the Ballesteros-Weinstein scheme). Finally, local sequence alignment between the structurally resolved N-terminus of GPR151 (PDB ID: 9W3L) and the endogenous galanin peptide (PDB ID: 7WQ3) was performed using MAFFT (L-INS-i, --localpair --maxiterate 1000), and their three-dimensional structural superposition was generated and visualized in PyMOL.

#### GPR151 Protein Modeling, SNAP-37789 Docking and Molecular Dynamics Simulation

The refined inactive GPR151 structure (PDB ID: 9W3L), for which missing regions were modeled using the high-confidence AlphaFold structural prediction AF-Q8TDV0-F1, was used in docking studies and molecular dynamics (MD) simulations. Ab initio conformational analysis and geometry optimization of SNAP-37889 were performed at the HF/6-31G* level of theory. The obtained energy minimum was docked into the binding cavity using GNINA. The SNAP-37889-bound GPR151 complex was embedded in a lipid bilayer box constructed using PACKMOL-Memgen, containing 1-palmitoyl-2-oleoyl-sn-glycero-3-phosphocholine (POPC), water molecules, and a 0.15 M concentration of Na+ and Cl− ions. MD simulations of the system were performed with AMBER26 using the ff19SB force field for the protein, Lipid21 for the lipids, and the GAFF2 force field for the ligand, using the protocol previously reported (https://doi.org/10.1021/acs.jcim.3c01054). The system was solvated using the TIP3P water model, and ions were described using Joung-Cheatham parameters. Following an equilibration process, three independent 1-μs unrestrained MD trajectories were generated at a constant temperature of 300 K. A time step of 2.0 fs was used for the integration of the equations of motion. Trajectory analysis was performed with cpptraj, GetContacts and MDAnalysis.

### Intra-IPN pharmacology during oxycodone self-administration in mice

#### IPN surgical procedures

Mice were anesthetized with isoflurane (1–3%) then positioned in a stereotaxic frame. Once anaesthetized, a hole was drilled in the skull and a stainless steel guide cannula with a dummy cannula in place was implanted above the IPN according to the following stereotaxic coordinates: AP -3.5, ML -/+1.7, DV -4.85, angle 20°. Mice were allowed to recover for at least 72 hours prior to behavioral testing.

##### Food responding and intravenous oxycodone self-administration procedures

Operant conditioning chambers (Med Associates, East Fairfield, VT, United States) were used to evaluate responding for food rewards and intravenous oxycodone infusions. Each chamber was equipped with two response levers (designated active and inactive), a cue light positioned above each lever, a food pellet dispenser located between the levers, and a computer-controlled infusion pump for delivery of intravenous drug infusions. Mice were food-restricted to maintain approximately 85% of their free-feeding body weight prior to operant training. Animals were initially trained to press the active lever for food pellets under a fixed-ratio 5 schedule with a 20-s timeout (FR5TO20). The inactive lever was also available throughout each session, and responses on this lever were recorded but had no programmed consequence. Food-reinforced training continued until mice demonstrated stable responding, defined as earning more than 20 food pellets during a 60-min session across two consecutive sessions.

Following the establishment of stable food-reinforced responding, mice underwent a second surgical procedure for implantation of intravenous catheters. Under 1–3% isoflurane anesthesia, catheters were surgically implanted into the left jugular vein and tunneled subcutaneously to a polyethylene catheter assembly secured to the animals’ backs. Following postoperative recovery, mice were trained to respond for intravenous oxycodone infusions (0.1 mg/kg) under the same FR5TO20 schedule of reinforcement during daily 60-min sessions. Delivery of an oxycodone infusion initiated a 20-s timeout period, which was signaled by a cue light above the active lever. During this timeout period, active lever responses were recorded but had no programmed consequence. Following each oxycodone self-administration session, catheters were flushed with heparinized saline and inspected for potential leaks or blockages.

###### IPN infusions

Following the acquisition of stable intravenous oxycodone self-administration, mice underwent two designated test sessions to evaluate the effects of pharmacological manipulation of the IPN on oxycodone self-administration. An internal cannula was inserted into the guide cannula and either vehicle or SNAP-398299 was infused. Mice were placed into individual cages and allowed to move freely during the infusions. After infusion, mice were placed back into their home cages for 30 min? before the start of the oxycodone self-administration session.

### Heroin self-administration and food-maintained responding in rhesus monkeys

#### Subjects

Male rhesus monkeys (*Macaca mulatta*) were housed individually in a stainless-steel chamber (64 × 64 × 79 cm) within a climate controlled-vivarium under a 12 h light/dark cycle (lights on at 6:00 a.m.). Each subject had continuous access to water and received High Protein Monkey Diet and fresh fruit daily, in addition to food earned during experimental sessions. All subjects were surgically prepared with an indwelling jugular or femoral intravenous (IV) catheter for IV self-administration procedures and had previously served in studies of cocaine or heroin self-administration.

#### Apparatus

Operant panel (28 × 28 cm) mounted on the front walls of the experimental chambers were equipped with response keys that could be transilluminated by red, green, or yellow stimulus lights (LEDs). The panels also supported an externally mounted pellet dispenser (Gerbrands, Model G5210) which delivered 1-g fruit-flavored food pellets (Formula 5TUR banana flavor, Purina Mills Test Diet, Richmond, IN, USA) and a syringe pump (Model B5P-1E, Braintree Scientific, Braintree, MA, USA) that delivered saline or heroin solutions through the IV catheter. All experimental operations were arranged via hardware interface (Med Associates, Inc.) using customized software programmed in MedState Notation.

#### Food- and heroin-maintained responding

Monkeys had been previously trained to press the response keys under fixed ratio (FR) schedules for either fruit-flavored food pellets or IV heroin. Daily 120 min sessions consisted of three response components separated by 10-min timeout periods. During the first and last components (Food 1 and Food 2, each 10 min in duration) a response key was illuminated with red lights, and 30 responses on the key resulted in delivery of a 1-g banana-flavored food pellet followed by a 20-s timeout period (FR30, 20-s timeout). During the second (drug) component, a response key was illuminated with green lights and IV injections of heroin or saline were available under an FR30, 60-s timeout schedule for 100 min. During inter-component timeout periods, all lights were extinguished, and responses had no scheduled consequences.

A range of unit doses (0.001–0.1 mg/kg, IV heroin) was made available under the double alternation schedule with the caveat that occasionally, saline or a heroin dose was studied for one or three consecutive sessions to reduce schedule predictability.

#### SNAP-398299 pretreatment

Once responding was stable, testing with SNAP-398299 began. Injections of SNAP-398299 were delivered intramuscularly, 60 minutes preceding the start of a session in which a unit dose of 0.003 mg/kg/inj heroin was available. The primary dependent variables were the number of reinforcers (food pellets or injections) delivered per session.

## QUANTIFICATION AND STATISTICAL ANALYSIS

For every comparison shown in a figure, the exact value of n, what n represents, and the definition of center and dispersion are given in the corresponding figure legend, and the statistical test, test statistic, degrees of freedom and p value are listed in Table S1. n refers to the number of mice for behavioral, in vivo electrophysiological, fiber photometry, c-Fos and resting-state fMRI experiments; to the number of recorded cells, with the number of contributing mice stated alongside, for slice electrophysiology; to the number of independent experiments performed in triplicate for CODA-RET, BiFC, β-arrestin, cAMP, internalization and calcium-mobilization assays; to the number of imaging fields and contributing mice for the proximity ligation assay; and to the number of pooled samples, each prepared from several mice, for single-nucleus RNA sequencing and TRAP-seq, where the pooled sample is the unit of replication. Data are plotted as mean±SEM unless stated otherwise; cell-based concentration-response assays are plotted as mean±SD, and resting-state fMRI effects are reported as baseline-adjusted Hedges’ d with bootstrap 95% confidence intervals. Where individual points are shown, each point is one mouse, one cell or one independent experiment, as specified in the legend.

Behavioral, electrophysiological, photometry and cell-based assay data were analyzed in GraphPad Prism 10. Single-nucleus RNA sequencing was analyzed in Python using CellBender, Scrublet, Scanpy and Harmony; Visium HD data using cell2location; and TRAP-seq using DESeq2 1.44.0 in R 4.4.0. Resting-state fMRI data were preprocessed with ANTs, AFNI and the SPM ArtRepair toolbox and analyzed with Nilearn and the Brain Connectivity Toolbox. Phylogenetic analyses used IQ-TREE 2.

Significance was defined as a two-sided p<0.05. Comparisons following ANOVA were corrected using Šídák’s, Tukey’s, Dunnett’s or Holm-Šídák’s test, and non-parametric comparisons using Dunn’s test, as stated in each legend. Genome-wide analyses used Benjamini-Hochberg adjustment, with an adjusted p <0.05 for TRAP-seq and <0.01 for single-nucleus differential expression. Resting-state fMRI comparisons used permutation tests (5,000 permutations; 20,000 for time-resolved tests). The whole-brain c-Fos dataset reanalyzed from^28^ is reported with the uncorrected nominal p values of that study.

Normality was tested in GraphPad Prism before parametric analysis, and non-parametric alternatives were used when the assumption was not met. Two-sample comparisons used Welch’s correction, which does not assume equal variances, and mixed-effects models (REML) replaced repeated-measures ANOVA whenever values were missing.

Animals were randomly assigned to treatment groups before the start of each experiment. Marbles buried and social interaction were scored by an observer blinded to group assignment, with recordings identified by number only and no access to the group-assignment key. Male and female mice were analyzed separately in the Gpr151-KO oxycodone self-administration experiment; no other stratification was applied.

Animals were excluded only on predefined technical grounds, applied before analysis of the outcome measure. Viral targeting was verified post hoc by histology, and mice with misplaced injections were excluded, with the numbers excluded per group given in Method Details. For resting-state fMRI, four mice (1 mCherry, 2 hM4Di, 1 hM3Dq) were excluded because of susceptibility-induced image distortion from cement implants. For fiber photometry, the saline window of one mouse was excluded because oxycodone was given 25 s after that window began. For sequencing data, barcodes were filtered on detected genes, total counts and mitochondrial fraction, predicted doublets were removed, and Visium HD bins exceeding 20% mitochondrial transcripts were excluded, as detailed in Method Details.

