## Supplementary figures and images for "An orphan receptor reshapes opioid signaling and controls opioid intake"

### Figure S1 and Figure S2

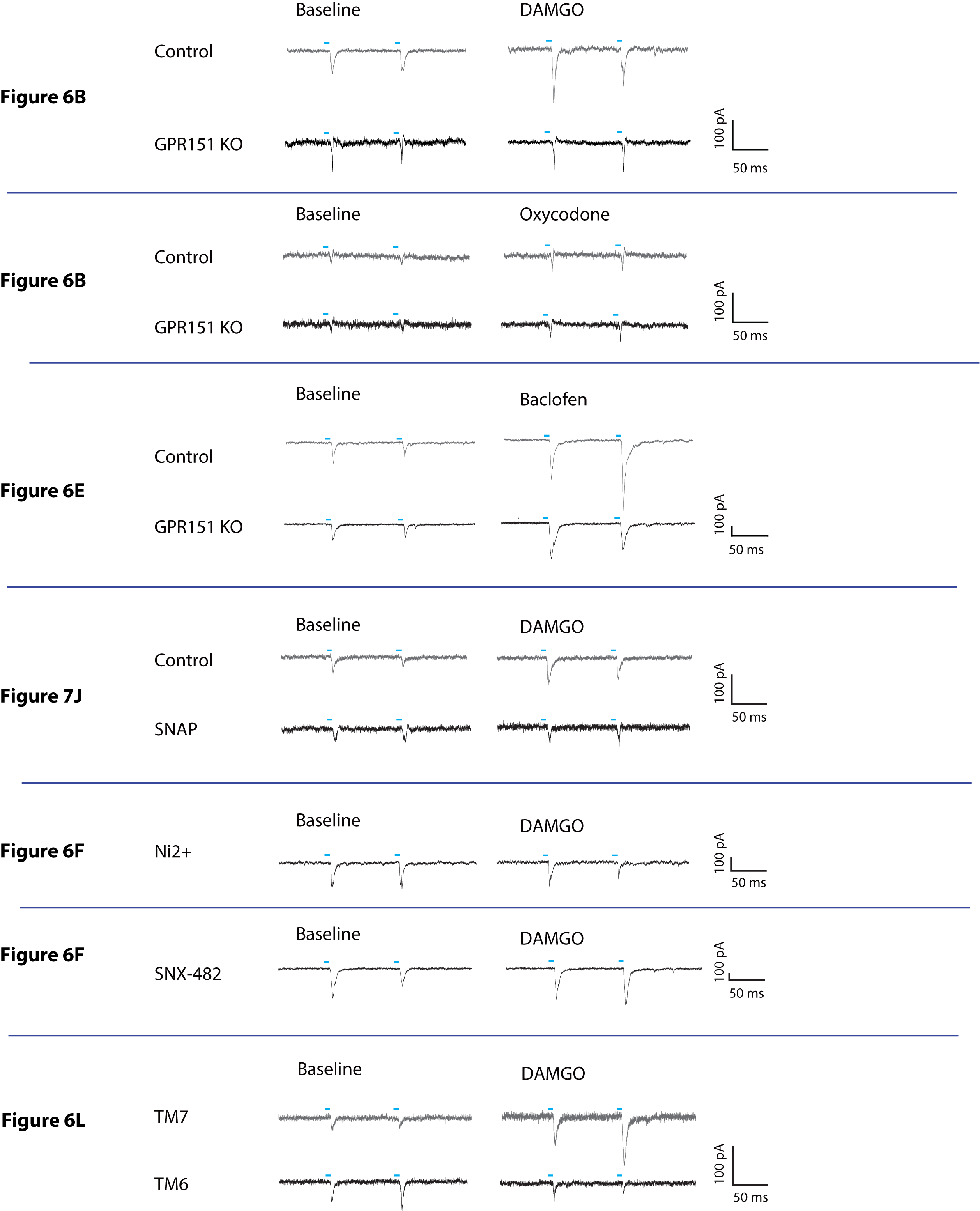
